# Human germline mutation hotspots span multiple genomic scales and highlight a prominent role of maternal mutagenesis

**DOI:** 10.64898/2026.12.16.774678

**Authors:** Nathan Cramer, Ziyue Gao, Priya Moorjani

**Author notes:** Corresponding authors: Nathan Cramer and Priya Moorjani. ZG and PM equally contributed to this work.

## Abstract

Mutation rates vary across the human genome, yet their spatial organization and underlying mechanisms remain poorly understood. We introduce HOTSPOTS, a wavelet-based method for detecting localized elevations in mutation density across genomic scales. Simulations demonstrate that the method is accurate and outperforms fixed-window approaches. Application to putatively neutral variants from 54,773 genomes of European and African ancestry in the Genome Aggregation Database identifies hotspots across seven mutation types that vary in genomic coverage (1–14% of the genome) and characteristic spatial scales (100kb – 10Mb). These hotspots are conserved between populations and enriched for de novo mutations but exhibit mutation type-specific associations with genomic features. Notably, hotspots for most mutation types show greater enrichment for maternal than paternal mutations, implicating both female germline-specific and sex-shared mutational processes in shaping regional heterogeneity. Our findings establish a framework for multiscale hotspot discovery and provide new insights into the mechanisms underlying mutation rate variation.

## Introduction

Germline mutations are the ultimate source of genetic diversity within and across species as well as the main drivers of evolution and the cause of many diseases. They are thought to arise from a combination of errors in DNA replication (e.g., the chance misincorporation of a base pair) or damage that is not repaired properly (e.g., the spontaneous deamination of methylated CpG sites)^1^. Understanding the rate and mechanisms by which mutations occur is of paramount importance for studies of medical genetics to interpret the incidence of de novo and heritable diseases and for evolutionary biology to accurately model genetic variation and identify targets of natural selection^2,3^.

Recent studies have characterized variation in human germline mutation rates along the human genome using both population genetic variation and *de novo* mutations (DNMs) identified in parent–offspring trios. Conceptually, DNMs provide the most direct measure of germline mutation rate variation, although selection during spermatogonial clonal expansion or prenatal development can influence which DNMs are observed in offspring^4–8^ The main limitation of DNM data, however, is their sparsity, which limits resolution and statistical power to detect subtle mutational patterns. In contrast, large population sequencing datasets contain millions of segregating variants that collectively provide a much denser record of mutations accumulated over many generations. Although patterns of standing genetic variation are also shaped by demographic history, recombination, and natural selection, models fitted to rare or putatively neutral variants reliably capture fine-scale mutation rate variation, including flanking sequence context effects, as demonstrated by their ability to predict the occurrence of DNMs in independent datasets^9–14^.

Analyses of standing genetic variation and DNMs have revealed substantial variation in human germline mutation rates at multiple genomic scales, ranging from individual nucleotides to megabase scale regions^12,15^. At fine scales, local sequence context is an important determinant of this variation^9,10^. Transitions at methylated CpG sites occur at around 10–20-fold higher rate than other mutation types, largely due to spontaneous deamination of methylated cytosines^15,16^. However, larger scale genomic and epigenomic features––such as DNA replication timing^17^, recombination rate^18^, GC content^19^, and chromatin state^20^––also influence the local mutation rate. For instance, megabase-scale variation in replication timing and chromatin state is associated with variation in specific mutation types, including transversions like C > A and T > A mutations^17^. Moreover, increased rates of de novo mutations have also been documented around recombination hotspots (extending 1–50 kb scales)^18,21^. These observations show that mutations do not arise uniformly across the genome or by a single biological mechanism and suggest that genomic regions may differ systematically in their susceptibility to particular mutational processes.

Intriguingly, maternally and paternally derived germline mutations also differ in mutation spectra (i.e., the relative frequencies of specific mutation types) and genomic distributions^22^. A striking example is maternal C>G mutations, which show strong age effects and cluster within several large-scale genomic regions, most notably on chromosomes 2, 8, and 16^22,23^. These patterns have been proposed to reflect DNA damage and repair processes in the maternal germline, including mutagenesis associated with double-strand-break repair^21,23,24^. How broadly such parent-of-origin differences extend to other mutation types, and at what genomic scales they occur, remains unclear.

Identifying mutation hotspots—regions with locally elevated mutation rates—and determining the approximate genomic scales at which they occur can shed light on the processes that shape regional mutation rates and how these patterns evolve. In particular, the spatial scales of hotspots may provide clues to the underlying mechanisms, distinguishing processes that act locally, such as those associated with sequence context or DNA repair, from those that operate over broader genomic domains, such as replication timing or chromatin organization. Characterizing the spatial distribution and clustering of hotspots across mutation types may further reveal differences in the genomic organization of distinct mutational processes. Overlap among hotspots for different mutation types may point to shared genomic determinants or even common mutational mechanisms. Comparing the enrichment of maternal and paternal DNMs within hotspots can provide insights into their origins and help assess whether these hotspots reflect elevated mutability in the male germline, the female germline, or both, and whether these patterns vary by mutation type. Mutation spectra vary among human populations^25,26^, suggesting that mutational processes can evolve over relatively short timescales and raising the possibility that the spatial distribution of mutations across the genome may also change over time. Comparing mutation hotspots across populations can thus help establish whether regional patterns of mutability are largely conserved or have diverged, providing insights into the relative contributions of conserved genomic features and evolving genetic or environmental factors to regional mutation rate heterogeneity.

Most existing approaches to characterizing regional mutation rate variation rely on aggregating mutations within predefined genomic windows (referred to as naive or fixed-window approach), often at a single spatial resolution. However, the genomic scales over which different mutational processes operate are generally unknown and may vary substantially across mutation types. Small windows can capture localized increases in mutation density but are sensitive to stochastic noise, whereas larger windows provide more stable estimates at the cost of obscuring localized signals or merging distinct hotspots into broader regions. Furthermore, hotspot detection can depend on the placement of window boundaries, potentially splitting a hotspot across adjacent windows depending on their size. Consequently, fixed-window approaches may fail to capture the full spatial architecture of mutation rate variation, particularly when hotspots occur at multiple genomic scales. In addition, different mutation types may vary at regional rates across different scales. A framework that systematically evaluates mutation rate variation across spatial resolutions is therefore needed to identify hotspots, determine their characteristic genomic scales, and investigate their spatial organization.

Motivated by these considerations, we introduce a new method, HOTSPOTS (Hierarchical Organization and Tracking of Spatial Patterns Of muTation across Scales) that uses a multiresolution, wavelet-based approach for detecting mutation hotspots. This approach allows us to identify mutation hotspots reliably by minimizing the impact of stochastic noise compared to a naive, fixed-window based approach. Our method also enables comparison of mutation density across multiple wavelet resolutions to identify the genomic scales with the strongest signals. We apply our wavelet approach to 54,773 (34,029 non-Finnish European and 20,744 African/African American) genomes from the Genome Aggregation Database (gnomAD)^14^ and investigate the genomic distributions and characteristics of the mutation hotspots to gain insights into their underlying biological mechanisms. We examine hotspot overlap across ancestries to assess their evolutionary conservation and across mutation types to identify potential shared or mutation type-specific mechanisms. We further investigate the enrichment of genomic and epigenomic features—including CpG methylation, replication timing, and recombination rate—and assess the relative contributions of the maternal and paternal germlines to hotspot formation. Together, these analyses establish a new framework for multiresolution mutation hotspot discovery and provide insights into both the genomic distributions and biological mechanisms of mutation hotspots.

## Results

### A multi-scale, wavelet framework for mutation hotspot detection

We developed HOTSPOTS, a multi-scale, wavelet-based framework to identify mutation hotspots and characterize their spatial organization. The central intuition is that mutation hotspots represent regions of elevated mutation density relative to their surroundings, and may span variable genomic distances depending on the underlying mutational processes. A wavelet transformation is a signal-processing method that detects localized variation in data (here, variant density across the genome) at multiple spatial scales^27^. This is achieved by shifting and scaling a wavelet function (e.g., a localized oscillation with positive and negative components) along the genome at varying genomic scales. A key advantage of this approach is that it does not require a predefined, fixed window size. Instead, by examining variation across multiple scales, it distinguishes narrow, localized hotspots from broader regions of mutation enrichment and identifies the genomic scale that best captures the spatial organization.

We applied the continuous wavelet transform (CWT) using the Ricker wavelet function and calculated its correlation with the local variant density, generating wavelet coefficients that capture the variation in mutation density across genomic scales (Fig. 1A; see Methods). Smaller scales capture narrow, localized enrichments, whereas larger scales capture broader patterns of enrichment while reducing the influence of fine-scale fluctuations. To assess statistical significance, we generated *N* randomized chromosomes that preserve the length and structure (e.g., missing variants) of the original data and computed their wavelet coefficients to obtain a null distribution at each genomic scale. We defined ‘mutation hotspots’ as 1 kb windows where the wavelet coefficients are significantly higher than expected under this null distribution (*Z*-score > 1.96 after multiple hypothesis testing) and merged adjacent significant windows into contiguous ‘mutation hotspot intervals’. We quantified hotspot signal strength using the mean squared wavelet coefficients within hotspots, standardized relative to null distribution to obtain a signal Z-score (see Methods). Comparing the signal Z-scores across scales identifies the genomic scale at which the hotspot signal is strongest. This framework allows us to systematically identify statistically significant mutation hotspots and quantify the strength of their spatial clustering across genomic scales, providing a basis for comparing hotspot architectures among mutation types.

**Figure 1:**
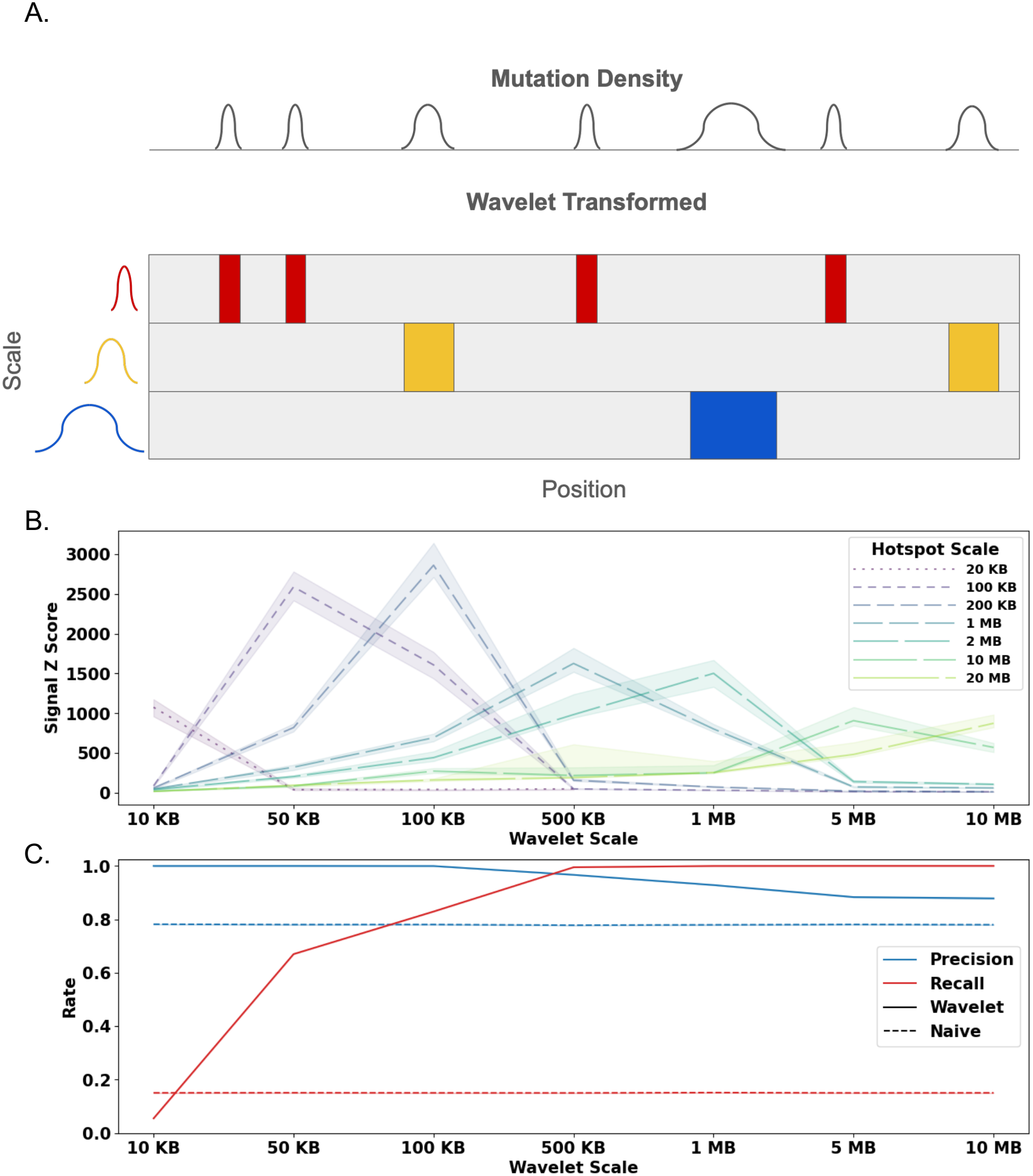
(A) Graphical representation of wavelet transformation method and hotspot detection. (B) Mean signal Z score values across all simulated 100 MB chromosomes (n = 22, jackknife resampled) per simulated hotspot scale. (C) Method performance across wavelet scales. Precision and recall rates of the method’s hotspot discovery compared to a naive thresholding approach of 1 kb windows.

To benchmark our wavelet method, we generated several sets of simulations, each consisting of 25 chromosomes of 100 Mb each. Within a given set of simulations, all mutation hotspots had the same fixed cumulative coverage; hotspot widths *W* varied across sets ranging from 20 kb to 20 Mb. We chose estimates of mutation density and mutation opportunity (the number of accessible bases) to match the estimates in real data as seen in nonCpG C>T variants in gnomAD non-Finnish Europeans^14^. On average, simulated mutation hotspots had 1.5-fold higher variant density than the chromosome-wide background rate (see Methods). To evaluate how accurately our method recovers a relationship with true hotspot scale, we randomly sampled 22 chromosomes across 50 replicates for each hotspot scale and tested whether the inferred wavelet scale yielding the highest signal Z-score matches the true simulated hotspot scale. Across all tests, we find that the inferred wavelet scale is consistently half the simulated hotspot scale (Fig 1B). This relationship follows from the Ricker wavelet’s geometry: its positive central lobe spans [−s, s] and its hotspot width W peaks at s = W/2 or W/√2 depending on normalization^28^ (see Methods). Given our discretely spaced scales, inferred scales fall within this range, consistent with observations in simulations.

We evaluated the precision and recall and compared our method with a naive fixed-window based approach that infers mutation hotspots as 1 kb windows with mutation density exceeding 1.96 standard deviations above the chromosome-wide mean. The wavelet approach achieves high precision (>0.8) across all genomic scales, while recall increases with scale, exceeding 0.8 at scales ≥100 kb. At larger scales, both recall and precision remain high. In contrast, the naive approach shows uniformly high precision (∼0.8) and low recall (∼0.15) across genomic scales (Fig 1C). These results suggest that the wavelet approach performs reliably across scales and outperforms the naive fixed-window approach by reducing the influence of local stochastic fluctuations while uncovering broader spatial patterns of mutation enrichment.

## Mutation hotspots reflect variation in germline mutability at distinct genomic scales

To characterize the genomic landscape of mutation hotspots, we applied our wavelet framework to polymorphism data from the Genome Aggregation Database (gnomAD)^14^. We focused on two continental ancestry groups: non-Finnish Europeans (Nfe; n = 34,029) and Africans/African Americans (Afr; n = 20,744), comprising a total of 54,773 individuals. We used the Nfe dataset for our primary analyses, as its larger sample size provides greater statistical power for hotspot detection, and subsequently compared the inferred hotspot landscapes between populations. To minimize the influence of selection and missing data, we restricted our analyses to putatively neutral genomic regions, excluding exons, conserved regions, repetitive sequences, centromeres, and assembly gaps (see Methods). We used the major (most common) allele as the proxy for the ancestral allele. We classified each SNP into six disjoint classes based on the type of base pair substitution: T>A, T>C, T>G, C>A, C>G, and C>T (each including the corresponding substitution on the reverse complement strand, e.g., T>C includes both T>C and A>G substitutions). Given the hypermutability of CpG sites^29^, we further divided C>T SNPs into subtypes occurring in CpG and non-CpG contexts by considering the flanking base pair on either side of the variant. We partitioned the autosomal genome into 1 kb non-overlapping windows and removed any windows with fewer than 100 accessible bases. After filtering, we retained ∼2 Gb of the genome (in tiling 1 kb windows) containing around 106 million variants in Nfe and around 86 million variants in Afr (see Supplemental Methods 1.1). For each retained window, we calculated the mutation density defined as the number of variants normalized by the mutation opportunity.

Polymorphism density reflects not only the mutation rate but also population-genetic processes, including variation in coalescence times, linked selection, GC-biased gene conversion (gBGC) and ancestral allele mispolarization. We first asked whether hotspots identified from polymorphism data are indeed enriched for *de novo* mutations, which capture the mutation rate in a single generation and are largely unaffected by natural selection or other evolutionary processes. To this end, we compared mutation hotspots identified in the Nfe dataset with an independent dataset of approximately 610,000 *de novo* mutations (DNMs) identified from 5,420 pedigrees from Iceland^30^. For each mutation type and scale (50 kb to 10 Mb), we compared the DNM density within hotspots with that in randomly selected size-matched regions (see Methods). Across genomic scales, hotspots of most mutation types except CpG > TpG are highly significantly enriched for DNMs (multiple testing corrected *p* < 1 × 10⁻⁴) (Fig. 2A). This finding supports that hotspots reflect elevated germline mutability rather than solely population-genetic processes.

**Figure 2.**
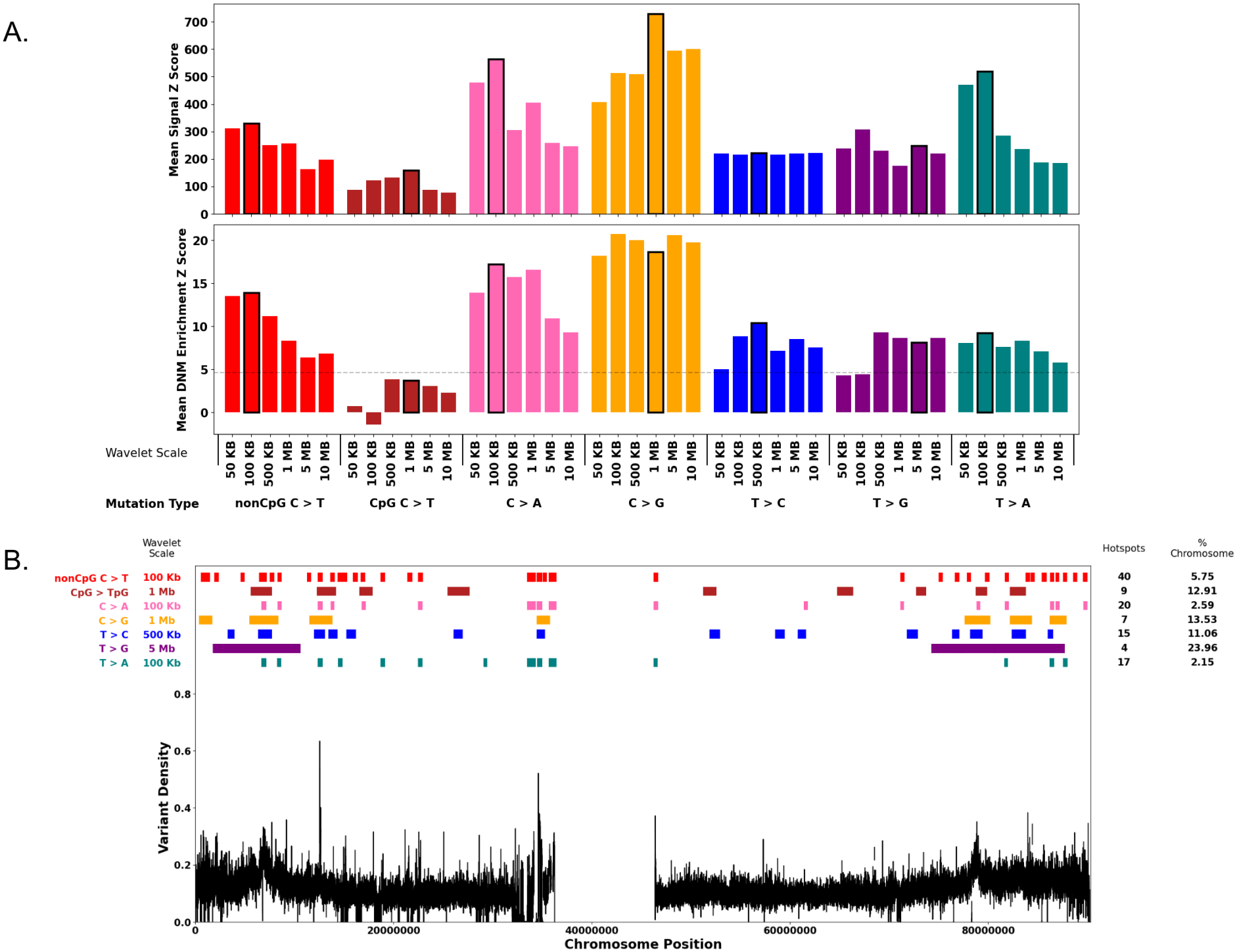
(A) (Top) Signal Z score (based on wavelet power) within detected hotspot windows relative to null chromosomes across analyzed wavelet scales. Mean values were generated using bootstrap resampling of hotspot windows. Black outlined values indicate scale chosen based on criteria. (Bottom) DNM enrichment Z score within hotspots detected across scales compared to size-matched randomly selected intervals across the genome. The horizontal dotted line indicates the Z score (∼4.61) corresponding to a p value of 1E-4 after multiple hypothesis testing. Black outlined values indicate scale chosen based on criteria. (B) Position distribution of hotspots by mutation type and the mutation density values from all combined mutation types on chromosome 16.

Among all mutation types, C>G hotspots show the most significant DNM enrichment at every scale (enrichment Z ≈ 18–21), consistent with previously described regions of clustered maternal C>G mutations^22,23^. The absence of significant DNM enrichment for CpG C>T hotspots is expected for two reasons. First, the CpG transition rate is governed largely by site-level methylation, which is high across most of the germline genome (Fig. 2A), leaving comparatively little regional variation once density is normalized by CpG opportunity^31,32^. Second, the per-site rate at methylated CpGs is high enough that polymorphism data approach saturation at gnomAD-scale sample sizes, with a large and growing fraction of methylated CpGs already carrying a C>T polymorphism^11,33^. Saturation compresses differences in variant density among regions, making the detection of CpG C>T hotspots underpowered in polymorphism data. As a result of inconsistent hotspot detection, CpG C>T hotspots exhibit small fold enrichments relative to other types (∼1.05–1.2; Supplemental Fig. S1B), suggesting that stronger hotspots may have been undetected by our method.

Finally, we sought to identify the characteristic genomic scale (between 50 kb to 10 Mb) of mutation hotspots for each mutation type by integrating two complementary measures: the strength of the hotspot signal (highest signal Z-score) and the degree of DNM enrichment within hotspots. For each mutation type, we selected the scale with the highest signal Z-score that also showed significant DNM enrichment, considering progressively lower-ranking scales when necessary (Fig. 2A). For non-CpG C>T, C>A and T>A, the signal Z-score and DNM enrichment both peaked at 100 kb, providing concordant support for this scale. For C>G, the signal Z-score peaked at 1 Mb, where DNM enrichment was also near its maximum. For T>G, the highest-ranking scale (100 kb) lacked significant DNM enrichment (Z-score < 4.6, corresponding to a *p* value of 1×10^-4^ after multiple hypothesis testing correction), so we selected the scale (5 Mb) with the second-highest signal Z-score. For CpG C>T, no scale met the stringent enrichment threshold; we selected 1 Mb based on the highest signal Z-score and significant enrichment at a less stringent threshold (multiple testing corrected *p* < 0.01). In our simulations, the selected wavelet scale falls approximately between W/2 or W/√2 of the simulated hotspot. Applying this approximate empirical relationship between the wavelet and the simulated hotspot scale, the estimated wavelet scales suggest hotspot widths approximately on the order of a 200 kb for non-CpG C>T, C>A and T>A; around 1–2 Mb for T>C, C>G and CpG C>T; and 5–10 Mb for T>G (Fig. 2B, Supplemental Fig. S2). These estimates are approximate, but they suggest that hotspots may vary in spatial extent across mutation types.

## Mutation hotspots exhibit distinct spatial organization across mutation types

Having established that mutation hotspots reflect variation in germline mutability and exhibit distinct characteristic genomic scales, we next examined their genomic organization in the Nfe dataset at the characteristic scale inferred for each mutation type, including their number, size, distribution, and overlap across mutation types. Figure 2B illustrates the distribution of hotspots along chromosome 16, highlighting differences in spatial organization across mutation types. Similar patterns are seen across other autosomes (Supplemental Figure S2).

### Number and size of hotspots

Across the seven mutation types, we identified 1,331 hotspots, ranging from 68 for T>G to 332 for nonCpG C>T across the genome (Supplemental Fig. S3). The variation in the number and size of hotspots largely reflects differences in their characteristic scales. Mutation types with smaller characteristic scales, including non-CpG C>T, C>A, and T>A (100 kb), have more numerous and shorter hotspots (178–332 hotspots; median length 117–120 kb). In contrast, mutation types with larger characteristic scales, including T>C (500 kb), C>G and CpG C>T (1 Mb), and T>G (5 Mb), have fewer but broader hotspots (68–214 hotspots; median length 518,000–5,255,500 bp). Hotspots were identified across 20 out of 22 autosomes for every mutation type, although their density varied considerably (0.27–28.74%) among chromosomes, after accounting for callable sequence length (Supplemental Fig. S2). Chromosomes 20 and 22 lack T>G hotspots, although it is possible that this is due to the relatively small size of these chromosomes compared to other autosomes.

### Fraction of the genome covered by hotspots

We next quantified the fraction of the callable autosomal genome covered by hotspots of each mutation type. Hotspots occupied a relatively small fraction of the genome, ranging from approximately 1% for C>A and T>A to 14% for T>G (Figure 2B, Supplemental Fig. S1A). Genomic coverage generally increased with characteristic scale: mutation types detected at 100 kb each covered ≤1.5% of the genome, whereas the larger scale mutations (T>G) covered ∼14%. Overall, 28% of the callable genome was covered by hotspots of at least one mutation type, while 2.3% was covered by hotspot intervals of three or more types. Despite their limited coverage, hotspots contained a disproportionate number of DNMs of the corresponding mutation type. Mean DNM enrichment in hotspots exceeded the genome-wide expectation by approximately 1.1-fold for CpG C>T to 2.5-fold for C>A and T>A (Supplemental Fig. S1B). Enrichment was highest for types detected at fine scales (C>A, T>A, non-CpG C>T) and lowest for those detected at coarse scales (CpG C>T, T>G), consistent with broader intervals diluting localized signal.

### Overlap with high-diversity regions and across mutation types

We investigated whether mutation hotspots primarily reflect regions of elevated overall genetic diversity or patterns specific to individual mutation types. We compared hotspots with regions of high diversity, defined as the top 5% of 1 kb windows ranked by total variant density across all mutation types. We found that 7–34% of hotspot windows overlapped these high-diversity regions (Supplemental Fig. S4), while 43% of high diversity windows fell outside hotspots of any mutation type. These results suggest that hotspots are not solely regions of elevated overall genetic diversity but instead capture mutation type-specific patterns. Nonetheless, hotspots of different mutation types frequently overlapped. Depending on the mutation type, 23–94% of hotspot windows overlapped hotspots of at least one other type (Supplemental Fig. S5A). Pairwise comparisons revealed two prominent patterns (Supplemental Fig. S5B). First, non-CpG C>T, C>A, and T>A hotspots, all identified at the 100 kb scale, showed extensive overlap with one another (42–81% pairwise overlap). Second, C>G hotspots frequently overlapped T>G hotspots and, to a lesser extent, T>C and CpG C>T hotspots (28–47%).

In sum, these results reveal both shared and mutation-type-specific patterns in the genomic distribution of hotspots, suggesting that multiple mutational processes contribute to their spatial organization.

### Mutation hotspot landscapes are broadly conserved across populations

Previous studies have shown that whole genome mutation spectra vary across human continental populations^25,26,34–36^, but whether these differences extend to the genomic spatial landscape of mutation hotspots remains unclear. To investigate this question, we applied the wavelet framework to the Afr dataset and compared the resulting hotspot landscapes with those identified in Nfe individuals. Approximately 72% and 66% of Nfe and Afr variants were unique to these respective populations, suggesting that a majority of the signal emerges from rare variants that are not shared between the populations. We used the same mutation-type-specific wavelet scales inferred for Nfe in Afr, due to a lack of DNM data for Afr to independently determine characteristic scales for Afr. We examined both the genomic overlap of hotspots between populations, including population-unique hotspots defined as intervals present in only one population, and the correspondence in strength of each mutation hotspot between the two populations.

Across all mutation types except CpG C>T, we consistently observed more (∼2–20%) hotspots in Nfe than Afr (Supplemental Fig. S3A), corresponding to 14–209% more population-unique hotspots in Nfe; however, for CpG C>T hotspots, there were more detected hotspots using Afr variants compared to Nfe variants (with ∼80% the Nfe-unique hotspots as Afr-unique hotspots) likely due to the CpG C>T saturation noted earlier (Supplemental Fig. S3B). As the Nfe dataset contains more individuals and consequently more polymorphic variants than the Afr dataset (Supplemental Table S2), we reasoned that these differences could reflect unequal statistical power rather than genuine population-specific variation in mutation hotspots. To assess the impact of sample size on hotspot detection, we used hypergeometric projection to adjust the Nfe allele counts to the Afr sample size (see Methods and Supplemental Methods 1.1). Following projection, the total number of Nfe hotspots decreased by an average of 15% across mutation types other than CpG C>T, which increased by ∼2% (Supplemental Fig. S3A). The negligible increase in CpG C>T hotspots after projection suggests CpG C>T saturation across the genome may artificially reduce hotspot detection. The apparent excess of Nfe-unique hotspots reduced from an average of 65% to 15% after hypergeometric projection. In particular, for T>G mutations, there were more Afr-unique than Nfe-unique hotspots following projection. This suggests that the original differences were mostly driven by unequal sample sizes (Supplemental Fig. S3B).

We next examined whether hotspots observed in one population also showed elevated variant densities in the other, regardless of whether they were independently identified as hotspots. For each set of Nfe- and Afr-hotspots, we calculated the fold enrichment of variant density relative to the corresponding genome-wide mean in both populations. Across all mutation types, the fold change exhibited strong concordance across populations (p < 1 × 10^-10^), ranging between 0.91 and 0.96 for all mutation types except for CpG C>T (Supplemental Fig. S6A,B). The weaker correlation between CpG C>T variant density is expected given the previously noted uncertainty in detection and weaker relative fold change DNM enrichment CpG C>T hotspot detection, both of which may reflect limited power to detect CpG C>T hotspots. These findings indicate that the genomic landscape of mutation hotspots is largely shared between European and African populations, even when differences in statistical power affect whether they are independently detected as hotspots. Given the greater statistical power of the Nfe dataset, we focused subsequent analyses on hotspots identified in Nfe individuals.

## Mutation hotspots are associated with distinct genomic and epigenomic characteristics

To investigate the biological mechanisms contributing to mutation hotspots, we examined their spatial organization and association with genomic features, including CpG methylation, replication timing, and recombination rate^20,37,38^. For each mutation type, we calculated the mean value of each genomic annotation with bootstrap resampling in order to compare them to the genome-wide average (Methods).

Given the well-established role of CpG methylation in promoting hypermutability of C>T mutations, we examined methylation patterns across mutation type hotspots using human spermatocyte bisulfite sequencing data^39^. We found that the CpG C>T hotspots, identified at the 1 Mb wavelet scale, have significantly higher mean CpG methylation than all other mutation type hotspots as well as the genome-wide average (Fig. 3A), consistent with methylation-driven cytosine deamination^40–42^. To assess the effect of extreme CpG methylation’s in the formation of CpG C>T hotspots, we determined the overlap between CpG C>T hotspots and 1 Mb windows with the top 5% of CpG methylation values. We found that around 30% of these windows overlap with detected hotspots, indicating that a majority of extreme 1 Mb CpG methylation windows are not considered hotspots by our analysis. This may indicate missing CpG C>T hotspot detection due to mutation saturation in polymorphism data. It may also suggest that high CpG methylation at this scale does not consistently drive CpG C>T hotspot formation. CpG C>T hotspots also have a lower mean CpG observed-to-expected ratios (O/E) than the genome-wide average value (Supplemental Fig. S7). These findings are consistent with methylation-associated cytosine deamination as a major contributor to CpG C>T mutagenesis and suggest that variation in CpG methylation may contribute to regional mutation rate heterogeneity even at megabase scales.

**Figure 3.**
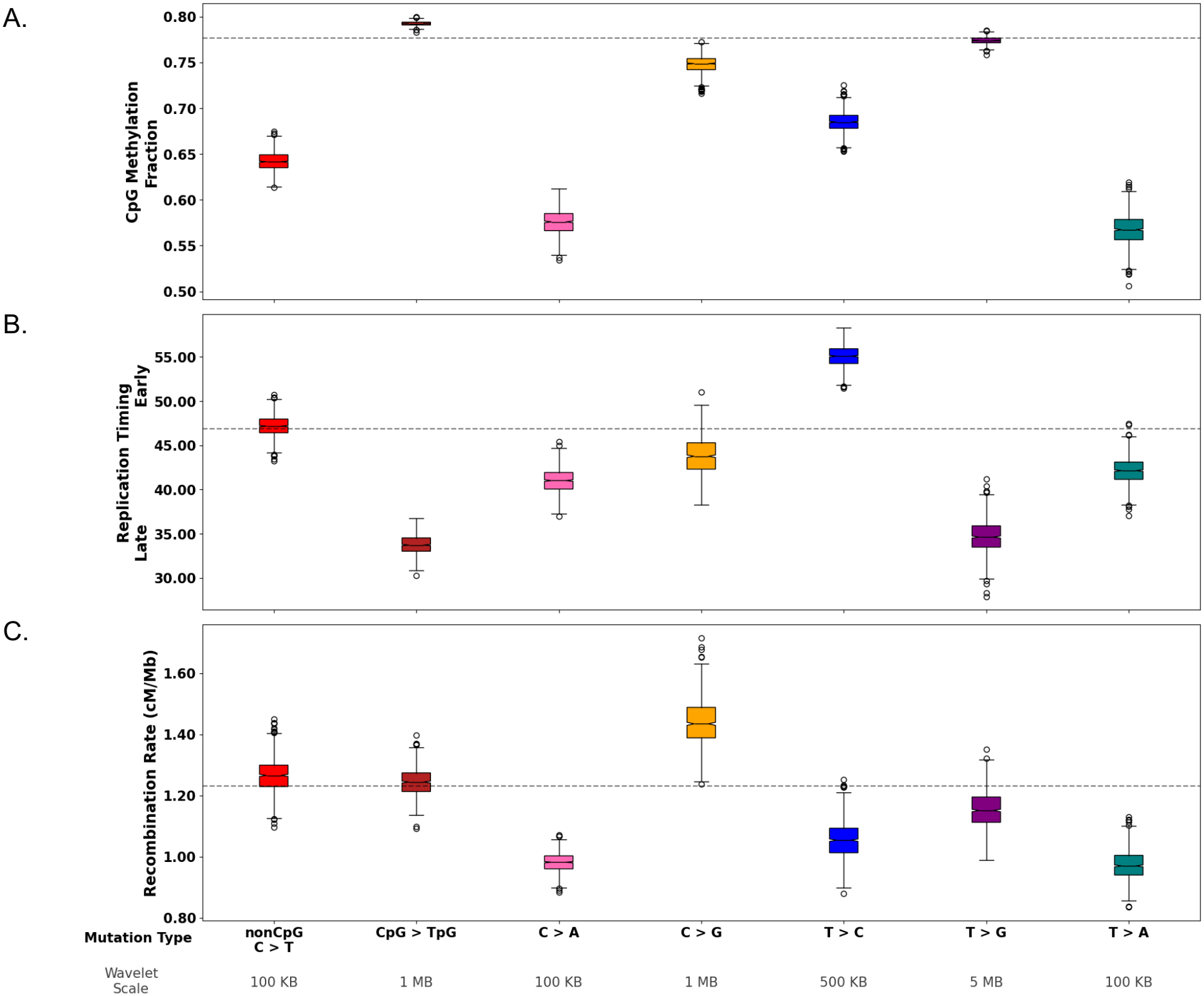
(A-C) Bootstrapped mean values within hotspots across 1,000 resamplings for CpG methylation fraction in spermatocytes, replication timing, and sex-averaged recombination rate, respectively. Dashed line indicates the genome-wide average across 1 kb windows.

We next examined associations between mutation hotspots and replication timing and recombination rate (see Methods). Hotspots of most mutation types are biased towards late replication. CpG C>T and T>G hotspots, detected at 1 Mb and 5 Mb, exhibit the latest replication timing, followed by C>A and T>A hotspots (both 100 kb) and, to a lesser extent, C>G hotspots. The late replication of C>A and T>A hotspots agrees with the strong association between replication timing and these mutation types^43^, whereas that of CpG C>T hotspots likely reflects their high methylation (Fig. 3A). Non-CpG C>T hotspots have replication timing similar to the genome-wide average, whereas T>C hotspots were significantly earlier replicating.

Hotspots vary in their association with recombination rates across mutation types. C>G hotspots exhibit the highest recombination rates (∼17% above the genome-wide average), whereas non-CpG C>T and CpG>TpG hotspots show only modest elevations. In contrast, hotspots for C>A, T>C, T>G, and T>A exhibit lower recombination rates, with the strongest reductions observed for C>A and T>A (∼21% below the genome-wide average). These associations are consistent with previous evidence of increased DNM rates, particularly for C>G maternally derived mutations, near meiotic crossover events^21^.

These analyses demonstrate that different types of mutation hotspots occupy distinct genomic and epigenomic environments, consistent with multiple biological mechanisms contributing to localized mutation rate variation.

## Mutation hotspots are preferentially enriched for maternally derived germline mutations

Germline mutations arise through distinct biological processes in the maternal and paternal germlines, which differ in their developmental histories, cell division dynamics, and DNA repair mechanisms^44–46^. The paternal germline undergoes continual replications during sexual maturity, whereas the maternal germline primarily remains in meiotic arrest, suggesting a bias toward replication-induced mutations in the paternal germline. Differences in underlying mutational mechanisms may give rise to distinct genomic distributions of maternal and paternal germline mutations. For instance, previous studies have identified large, megabase scale hotspots of C>G DNMs associated with maternal origin^22–24^, suggesting that some forms of regional mutation rate heterogeneity may originate from sex-specific mutational processes. However, it remains unclear whether maternal mutation hotspots occur across other mutation types and genomic scales, and whether spatial heterogeneity in paternal or maternal DNMs contributes equally to polymorphism-based hotspots. To investigate these questions, we compared the distribution of maternally and paternally derived DNMs within the mutation hotspots identified from population polymorphism data.

For each mutation type, we quantified the density of maternal and paternal DNMs within hotspots relative to randomly sampled, size-matched genomic regions outside hotspot intervals, using bootstrap resampling to estimate mean enrichment (see Methods). Despite being less than one-third as numerous as paternal DNMs in the dataset, maternal DNMs exhibit significant mean enrichment across all seven mutation types, ranging from 1.2–5.8-fold higher than null regions (Fig. 4). The strongest enrichment is observed at C>G hotspots, consistent with previous reports of spatial clustering of maternal C>G DNMs^22^. By comparison, paternal DNMs exhibit weaker enrichment for all mutation types. Direct comparison of the maternal to paternal enrichment values revealed consistent sex bias across multiple mutation types, with significantly greater maternal enrichment for nonCpG C>T, C>G, T>C, and T>G hotspots after multiple hypothesis testing (Supplemental Fig. S8). To assess paternal and maternal DNM enrichment at matched sample sizes, we randomly downsampled paternal DNMs to the number of maternal DNMs within each mutation type. With matched mutation counts, the results are concordant across all mutation type hotspots except T>A, indicating robust enrichment of both paternal and maternal mutation within nonCpG C>T, C>A, and T>C mutation type hotspots (Supplemental Fig. S9). These findings indicate that specific mutation type hotspots are preferentially associated with maternally derived mutations, suggesting a broader contribution of maternal germline processes to regional mutation rate heterogeneity than previously recognized.

**Figure 4:**
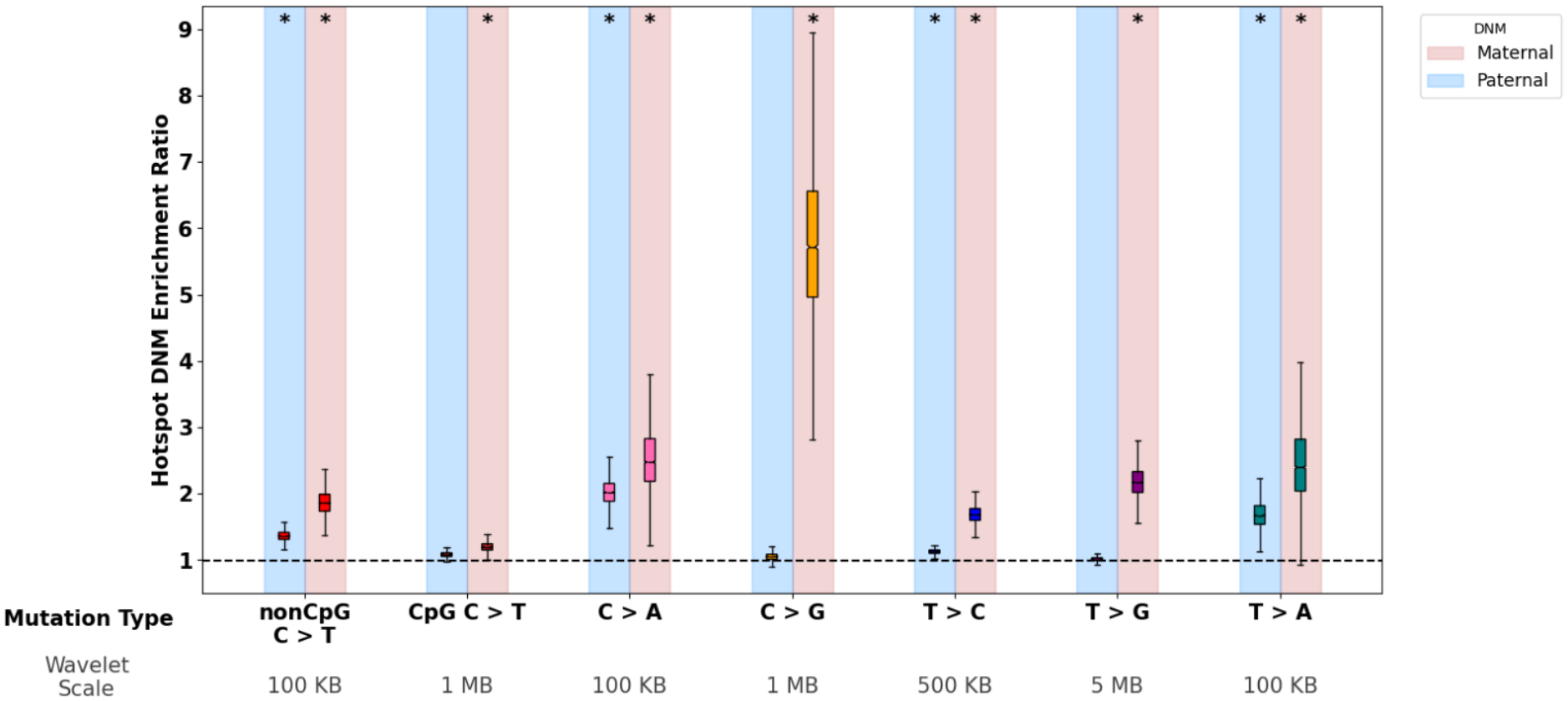
Bootstrapped DNM density enrichment ratios between hotspots and randomly selected genomic regions with 5,000 resamplings. DNM enrichment ratio analysis was repeated separately for DNMs of paternal and maternal origin. Black asterisks indicate ratio distribution significance (lowest 0.05 quantile value greater than 1 after multiple hypothesis testing). Outlier fliers are not shown.

We next asked whether the greater enrichment of maternal DNMs within hotspots reflects a broader pattern of maternal mutations to cluster across the genome. To quantify spatial clustering independently of hotspots inferred from population variation data, we calculated distances between neighboring DNMs along each chromosome and measured their dispersion using the coefficient of variation (CV) of inter-DNM distances. Paternal DNMs were subsampled to match maternal mutation counts. We used jackknife resampling across chromosomes to estimate mean maternal and paternal CV (Supplemental Fig. S10) and matched jackknife replicates to obtain the distribution of maternal-to-paternal CV ratios while accounting for chromosome-specific variation. Maternal DNMs are significantly more clustered than paternal DNMs for all mutation types except CpG C>T (Supplemental Fig. S10). As expected from previous results^22,23^, the maternal excess in clustering is the largest for C>G mutations.

The pronounced clustering of maternal C>G mutations has previously been linked to megabase-scale genomic regions enriched for maternal C>G mutations (CGERs)^22,23^. Given the greater spatial clustering of maternal DNMs across most mutation types, we asked whether these regions also contribute to the maternal DNM enrichment observed in hotspots of other mutation types. CGER-overlapping hotspots account for a substantial fraction of total hotspot coverage in every mutation type, ranging from ∼35% for CpG C>T and C>A to >65% for T>G and C>G (Supplemental Fig. S11). To determine how much they contribute to parental mutation enrichment within hotspots, we repeated the analysis after excluding hotspots overlapping CGERs. The remaining C>G, T>C, and T>G hotspots are no longer significantly enriched for maternal DNMs, suggesting that CGERs contribute substantially to maternal mutation enrichment for these mutation types. In contrast, non-CpG C>T, C>A and T>A hotspots retain significant enrichment of both maternal and paternal DNMs (1.3–2.3-fold), and T>C hotspots show weaker but significant paternal enrichment (∼1.1-fold) (Supplemental Fig. S12A). After downsamping paternal DNMs to match the number of maternal mutations, paternal enrichment remains significant in C>A and nonCpG C>T hotspots, with consistent trends in T>A and T>C hotspots despite loss of statistical significance. (Supplemental Figure S13).

Furthermore, DNMs have been shown to cluster near non-crossover (NCO) gene conversion events^30^, implicating meiotic recombination-associated repair as a potential source of localized mutations. Notably, NCO enrichment has also been observed within CGER regions. Given these observations, we asked whether recombination-associated DNA repair could be associated with the observed maternal enrichment, especially for C>G, T>C, and T>G hotspots.

We therefore compared the density of maternal and paternal non-crossover events within hotspots relative randomly sampled, size-matched genomic regions. Maternal and paternal NCO enrichment ratios ranged from 0.73 to 1.72 across mutation type hotspots (Supplemental Fig. S14). We found significant enrichment of maternal NCOs in nonCpG C>T, C>G, T>C, and T>G hotspots (Supplemental Fig. S14) and enrichment of paternal NCOs only in C>G hotspots. The maternal enrichment is in line with previously reported association between maternal C>G DNMs and NCO proximity^21^. However, after excluding CGER-overlapping hotspots, maternal NCO enrichment is no longer significant for any mutation type, whereas paternal NCO enrichment in C>G hotspots persists (Supplemental Fig. S12B). This suggests that the maternal NCO enrichment observed within hotspots is driven by CGER regions. Thus, maternal NCO and DNM enrichment in C>G, T>C and T>G hotspots is attributable to their overlap with NCO-containing CGERs, whereas non-CpG C>T, C>A and T>A hotspots reflect additional processes that act in both germlines. Together, these findings uncover both recombination-associated maternal DNM and sex-shared DNM enrichment across specific mutation types.

## Discussion

Our study provides a multiresolution framework for characterizing the genomic landscape of mutation hotspots in humans. Applying HOTSPOTS to polymorphism data from 54,773 gnomAD genomes and validating the inferred hotspots with independent de novo mutation data, we identified hotspots at distinct wavelet scales for different mutation types, corresponding to approximate hotspot widths of 100 kb to 10 Mb. Three main findings emerge. First, mutation types differ in the spatial scale at which their hotspots show strongest enrichment. Second, hotspots of different mutation types occupy distinct genomic environments. Third, maternally derived mutations are preferentially enriched in C>G, T>C and T>G hotspots, largely within previously described maternal C>G-enriched regions, whereas hotspots outside these regions are enriched for both maternal and paternal mutations.

Hotspot landscapes were also largely shared between European and African populations. Apparent differences in hotspot number were mostly explained by sample size, and variant density within hotspots was highly concordant between populations. Thus, although mutation spectra differ among human populations^25,26^, these differences do not appear to have substantially altered the regional distribution of hotspots. This is consistent with known population differences being modest and largely confined to specific sequence contexts, such as the TCC>TTC excess in Europeans^26^, rather than to broad genomic regions. Analyses of additional populations will help determine whether regional mutation hotspots are shared across human populations more broadly.

Previous studies have shown that human mutation rates vary from single nucleotides to megabase-scale regions ^12,15^, but these analyses typically aggregate mutations in predefined windows. By comparing signal across scales, we found that non-CpG C>T, C>A and T>A hotspots are best detected at ∼100 kb, whereas T>C, C>G, CpG C>T and T>G hotspots are best detected at 500 kb–5 Mb. We note that these inferred wavelet scales are likely not biased or driven by differences in genome-wide mutation type counts per 1 kb window (Supplemental Figure S15). The megabase scale of C>G hotspots agrees with the multi-megabase regions of excess maternal C>G mutation identified in pedigree data^22^. Even our finest hotspots, however, are one to two orders of magnitude broader than individual DNM clusters^23^ and the ≤40 kb windows around crossovers in which maternal mutation rates are elevated^21^. Population-based hotspots therefore do not capture individual mutational events. Instead, they capture regions in which such events, or broader regional processes, recur over many generations. Because the relationship between wavelet scale and hotspot width depends on hotspot shape and our scales are discretely spaced, these widths are best interpreted as approximate and ordinal.

The genomic features associated with hotspots largely agree with known determinants of mutation rate, with some differences. CpG C>T hotspots had elevated spermatocyte methylation, consistent with methylation-driven deamination, extending this relationship to megabase scales. Hotspots of most mutation types were biased toward late replication (Fig 3B), consistent with the well-established increase in mutation rate in late-replicating regions^17^. C>A and T>A also showed high signal and DNM enrichment at the 1 Mb scale. This suggests that their replication timing-associated hotspots operate at the megabase scale over which replication timing varies, and are only partly captured at 100 kb. Recombination rates were elevated in C>G hotspots, which is in line with strong evidence that DNMs, including maternal C>G mutations, are elevated near crossovers and non-crossovers^21,30^. However, it is possible that other hotspots show lower mean recombination because these localized effects are averaged over broader hotspot intervals. Finally, non-CpG C>T, C>A and T>A hotspots overlapped extensively (42–81%), which may reflect shared determinants such as late replication, but may also partly reflect their shared detection scale.

The most notable finding is the more pronounced enrichment of maternal DNMs within hotspots. Maternal DNMs were enriched in hotspots of all seven types, with nonCpG C>T, C>G, T>C, and T>G having significantly enriched maternal mutations compared to paternal mutations; in addition, maternal DNMs were also more clustered genome-wide. Previous studies identified maternal clustering mainly for C>G mutations, concentrated in a few large regions and increasing with maternal age^22–24^. Our results show that these regions may also be mutagenic in the female germline for other mutation types. CGER-overlapping C>G, T>C, and T>G hotspots with maternal NCO enrichment support the proposal that double-strand-break repair during oogenesis contributes to maternal mutation clustering^21,24^. In contrast, non-CpG C>T and C>A hotspots outside these regions were enriched for both maternal and paternal DNMs with similar magnitudes of enrichments, pointing to additional sex-shared processes. Thus, rather than a broadly maternal hotspot landscape, our results suggest a small number of regions with strong female germline-specific mutagenesis across several mutation types, superimposed on hotspots shared by both germlines. While recombination-associated mutagenesis within CGERs accounts for much of the maternal enrichment in some hotspot types, persistent DNM enrichment outside CGERs and the association of C>G hotspots with paternal NCOs implicate both female germline-specific and sex-shared processes in shaping regional mutation rate heterogeneity.

Our study has several limitations. Polymorphism density reflects not only mutation rate but also coalescence times, linked selection, GC-biased gene conversion and ancestral allele mispolarization. DNM validation indicates that hotspots largely reflect germline mutability, but these processes may still affect hotspot boundaries and strengths. CpG C>T hotspot detection is limited by saturation of polymorphic CpG sites, so our understanding of the CpG C>T hotspot landscape is likely incomplete. We focused on a single characteristic scale for each mutation type, although hotspots may occur at multiple scales and reflect distinct mutational processes. Future studies integrating finer genomic scales and extended sequence-context mutation signatures could help resolve these mechanisms^9,10,12^. Additionally, our analyses of DNMs, parent-of-origin, and NCOs rely on a single Icelandic pedigree dataset^30^, and population comparisons were limited to two ancestry groups. Independent datasets and broader population sampling will help establish the generality of our findings. Overall, our results reveal that germline mutation rate heterogeneity is organized across multiple spatial scales, reflecting contributions from shared and sex-specific mutational processes.

## Methods

### Data description and filtering

We used polymorphism data from the Genome Aggregation Database (gnomAD v.3.1.2)^14^. We focused on two continental ancestry groups: non-Finnish Europeans (Nfe; n = 34,029) and Africans/African Americans (Afr; n = 20,744), comprising a total of 54,773 individuals. Variants were initially filtered according to the PASS flag in the gnomAD VCF files. Next, we excluded regions that overlap: (i) repetitive regions annotated by RepeatMasker^47^, (ii) exons based on GENCODE^48^, (iii) conserved regions based on PhyloP scores greater than or equal to 1.3, based on a 241-way mammalian genome alignment^49^, and (iv) variants with allele numbers (number of individual chromosomes across dataset with an allele at a specific site) below 80% of the total sampled chromosomes. For multiallelic sites, we split the variants into multiple variants at the same position with the same reference allele and different alternate alleles.

### Variant polarization

To classify variants into mutation types (e.g., C>G, T>A, etc.), we polarized alleles using major allele polarization. We inferred the ancestral state of each variant using the major allele inferred from allele frequencies across all individuals in the gnomAD dataset (n = 76,156). Variants with non-reference allele frequencies ≤ 0.5 retained their original polarization, such that reference alleles were considered ancestral, whereas variants with non-reference allele frequencies > 0.5 were repolarized such that the reference allele was treated as the derived allele. For each repolarized variant, the reference allele was replaced with the alternate allele to generate an updated FASTA file for downstream analysis to estimate mutation opportunity. A small minority (0.11%) of all variants occurred at multiallelic sites that were repolarized. Due to the incredibly small number of multiallelic sites repolarized, all variants were treated individually against the reference using the same polarization criteria.

### Population-specific variant filtering

Following polarization, we applied variant filtering based on non-Finnish European (Nfe) allele counts for all primary analyses, except for analyses comparing mutation hotspot distributions across Nfe and Afr. We included all Nfe and Afr variants with a population allele count of 1 or greater. After this filtering, there were 106,551,060 remaining variants from the Nfe population and 87,396,562 variants in Afr (Supplemental Table S2).

### Estimation of mutation density and mutation opportunity

We partitioned the human reference genome into non-overlapping 1 kb windows and counted the number of variants belonging to each of the 7 mutation type categories. Mutation opportunity was also calculated within these windows using FASTA files masked for previously described repeats, putatively conserved sites, and exons, as described above. We excluded 1 kb windows with fewer than 100 accessible sites (after masking) from analysis. Furthermore, we also excluded 1 kb windows overlapping centromeres and gaps that exceeded 50 kb from all analysis. Overall, this left 2,065,633 tiling 1kb windows (72% of total genome length). Within these remaining 1 kb windows, there were 105,447,687 Nfe variants and 86,489,310 Afr variants, indicating that excluded 1 kb regions contain only ∼1% of all filtered variants in either population.

### Continuous Wavelet Transformation

For both simulations and analysis of true data, input variants were aggregated according to position into 1 kb windows spanning chromosomes and normalized by mutation opportunity (the number of sites where a variant could occur) to calculate mutation density. Missing values in 1 kb windows were replaced with zero, as the wavelet transformation requires contiguous data without missing values. On each chromosome, mutation density values were transformed into wavelet coefficients using the PyWavelets *cwt* function with Ricker (‘mexh’) wavelet and a precision value of 20^50^.

### Local Wavelet Coefficient Z Score Calculation

For each chromosome and mutation type, *N* null chromosomes were generated by randomly sampling genomic 1 kb windows for each non-NaN window in the observed chromosome. Each chromosome matches the length and missing data loci of the true chromosome. CWT was individually applied using the same parameters and wavelet scales as on the true chromosome. At each matched 1 kb position along the null chromosomes, the mean and standard deviation of the wavelet coefficient distribution were computed using all *N* null chromosomes. Z scores per 1 kb window were calculated using the input chromosome’s wavelet coefficients.

### Signal Z Score Calculation

At a given wavelet scale, the mean wavelet coefficient at each 1 kb window across null chromosomes was treated as 1 kb noise. Within the combined kb windows determined as hotspot windows, the mean squared wavelet coefficient (MSWC) of the true input data and mean squared wavelet coefficient of the null chromosome data were calculated. A z-score is calculated for the true MSWC using the null MSWC distribution.

### Hotspot Detection

1 kb windows’ wavelet Z scores were thresholded according to a user defined p value, accounting for multiple hypothesis testing. For simulation analysis, a threshold of 4.89 (corresponding to a p value of 0.05/100,000) was used to define hotspot windows. Adjacent 1 kb hotspot windows were combined into larger hotspot intervals.

For all other analyses, hg38 (excluding sex and mitochondrial chromosomes) was broken into non-overlapping, tiled 1 kb windows. For each of the 7 strand-independent mutation types as well as combined mutation counts, variants were counted within 1 kb windows. Counts were normalized by corresponding mutation opportunity base counts to calculate mutation density values. Windows with mutation opportunities lower than 100 bases were marked as missing data due to possible issues with sparsity and artificial inflation of mutation density at low mutation opportunity values. Windows overlapping known gaps and centromeres of sizes greater than 50 kb were also replaced with missing values. 1 kb windows with missing values were replaced by zero values. Wavelet transformation was performed at the following wavelet scales: 50 kb, 100 kb, 500 kb, 1 Mb, 5 Mb, and 10 Mb. p values were Bonferroni-corrected based on the total number of 1 kb windows within each analyzed chromosome. 1 kb windows’ Z scores were thresholded according to a 0.05 p value threshold, accounting for multiple hypothesis testing per chromosome. Adjacent 1 kb hotspot windows were initially combined into wider hotspot intervals. Hotspots were removed if they were only 1 kb in length. To account for interspersed missing data and gaps, hotspot boundaries were iteratively extended by 1 kb on both the 5′ and 3′ ends and subsequently merged with adjacent hotspots until the total number of hotspots remained constant for one iteration. As an initial filter, hotspots with zero mutation counts or gap overlaps were excluded from analysis. Any hotspot regions with > 75 % inaccessible bases (ambiguous or masked) across all windows were removed from downstream analysis. Hotspots with mean mutation density less than the genome-wide mean per 1 kb window were also excluded. Hotspots with intervals smaller than half the wavelet scale were removed from downstream analysis.

### Simulated Chromosomes and Accuracy Metrics

All simulated chromosomes were 100 Mb in length. A 1 Mb gap was randomly added to each chromosome using a uniform distribution. The mutation opportunity (MO) per 1 kb window was assigned using a bin(1000,0.14) distribution, resulting in a 140 nucleotide mean mutation opportunity per 1 kb window to reflect the approximate mean nucleotide opportunity across all true analyzed 1 kb windows for nonCpG C > T mutations. Hotspot windows were randomly assigned, with placement constrained such that they did not overlap the gap interval and had midpoints separated by at least five times the hotspot scale. Non-hotspot and hotspot mutation counts per 1 kb window were drawn from bin(MO, 0.097) and bin(MO, 0.1455) distributions, respectively, to reflect mean variant densities observed in gnomAD non-Finnish European filtered variants with allele frequencies less than 0.99. Mutation density values were calculated by dividing mutation counts by mutation opportunity. Simulated hotspot scales included 20 kb, 100 kb, 200 kb, 1 Mb, 2 Mb, 10 Mb, and 20 Mb. For each hotspot scale condition, 25 chromosomes were simulated; every chromosome was spanned by a total 20 Mb of hotspot windows. The wavelet transformation method was applied to chromosomes in each of the hotspot scale simulations. For each replicate, 22 out of the total simulated chromosomes were randomly drawn for a total of 50 replicates per scale. Wavelet scale for hotspot detection was determined by the max signal Z score in each replicate. Precision and recall were determined at a 1 kb window resolution and were related to the number of matching windows between true and inferred hotspot intervals. 95% confidence intervals were calculated using the all replicates per hotspot scale. A naive thresholding approach was also applied to all replicates. 1 kb windows with mutation densities that were 1.96 standard deviations above the chromosomal mean were considered to be hotspot windows.

### DNM Enrichment Z Score Calculations and Enrichment Ratios

DNM enrichment was determined using available *de novo* mutation count data from Palsson et al. 2025 (see Supplemental Methods for more detail). For each mutation type hotspot set, an equal number of random genomic intervals were sampled based on randomly drawn true hotspot lengths. Randomized regions were retained if they did not overlap hotspots of any mutation type and had < 75 % inaccessible bases across all bases. For each sampling, the DNM density across these sampled regions was calculated. Resamplings of random regions were repeated 100,000 times for each set of mutation type hotspots. Using this distribution, Z scores were calculated based on the DNM density (sum of all DNMs within hotspots/total mutation opportunity) for each set of mutation type hotspots. This analysis was repeated for all analyzed wavelet scales.

For mean maternal and paternal DNM enrichment ratios within hotspots, a matched number of size-matched control regions and hotspots were resampled with replacement to equal hotspot counts. In this case, per mutation type, hotspots were randomly sampled with replacement to equal the total number of hotspots. An equal number of random genomic regions were also sampled. The total maternal and paternal DNM densities were calculated in sampled hotspots and random regions, and ratios were calculated between sampled hotspots and random regions for respective mutation types. This was repeated 5,000 times per mutation type to build enrichment ratio distributions.

### Genomic Characteristic Window Values

All unprocessed genomic characteristic data were obtained from sources detailed in Supplemental Table S1. CpG methylation data were lifted over from T2T-CHM13 to hg38, and Repli-seq data were lifted over from hg19 to hg38 prior to calculating values for each genomic window. Recombination rates were retrieved from the sex-averaged deCODE genetic map. GC content and CpG observed-to-expected ratios were calculated for each 1 kb window using hg38 reference sequences masked according to the variant filtering criteria described above and adjusted for major allele polarization. The same tiled 1 kb genomic windows used to calculate variant and mutation density. For CpG methylation fraction and replication timing, the bedtools *map* function was used to calculate the mean value within each 1 kb window.

For CpG methylation fraction and replication timing, mean values of all analyzed genomic characteristics were calculated within hotspots based on mean values across 1 kb windows. For every hotspot, length-weighted mean recombination rates were calculated using all overlapping map intervals. Overlapping map intervals’ rates were weighted by the number of base pairs shared with a given hotspot. The sum was divided by the total number of hotspot bases the map covers, giving the genetic length of the hotspot in cM divided by its physical length in Mb. A similar approach was applied to all 1 kb windows across the genome in order to determine their length-weighted mean recombination rates. To calculate all genomic characteristics’ mean value distributions for each set of mutation type hotspots, random hotspots were sampled with replacement to calculate individual mean values. This was repeated 1,000 times to calculate combined mean hotspot value distributions.

### Hotspot Window Overlap Analysis

Overlap between sets of hotspots was calculated based on total 1 kb overlap. Fractions were calculated using the total number of hotspot windows from one set, which is considered the denominator. For overlap with all mutations combined hotspots, the individual mutation type hotspots were used as denominators.

### Bootstrapped Per 1 kb Mean DNM Fold Change Above Genome-Wide

Random 1 kb windows overlapping each mutation types’ hotspots were resampled. A matched number of genome-wide 1 kb windows (excluding hotspot windows) was also sampled with replacement. The mean DNM density (corresponding to hotspot type) was calculated for both samples, and a ratio between hotspot and genome-wide means was determined. This FC calculation was repeated 500 times per mutation type to generate a distribution and confidence interval. It was also repeated using 1 kb windows with GC content within 1.96 standard deviations of the respective hotspot windows’ mean GC content.

### DNM Clustering Analysis

For each mutation type and parental origin category, distances between adjacent de novo mutations were calculated on each chromosome. The coefficient of variation (CoV) was determined based on the distribution of DNM distances on individual chromosomes. Jackknife resampling was applied to all autosomes to calculate mean CoV values for maternal and paternal DNMs. Matched jackknife resampling means were divided to determine the distributions of maternal-to-paternal clustering ratios.

### Population hotspot analysis

Hotspots were detected using the same approach and chosen wavelet scales with Afr variants as were previously detected using Nfe variants. To generate downsampled Nfe variants, hypergeometric projection was applied to variant Nfe ACs to determine their probabilities of being sampled using Afr ANs (see Supplemental Materials and Methods 1.1 for more detail). Variants were then sampled randomly (using binomial random variables) based on these calculated probabilities. Downsampled variants were used to detect hotspots in a similar manner to Afr and Nfe variants. Unique hotspots between Nfe and Afr hotspots were defined as those with no overlap with the other populations’ hotspots.

## Acknowledgements

We thank Daniel Rokhsar, Liana Laureau, and Ksenia Krasileva and Moorjani and Gao labs for helpful discussions and feedback on the analyses. NC was supported by the NSF Grant DGE 2146752 and NIH Grant R35GM142978 to PM. ZG was supported by NIH Grant R35GM146810. PM was supported by Burroughs Wellcome Fund Careers at the Scientific Interface and NIH R35GM142978. We used Claude Opus 5.5 and ChatGPT 6 for portions of coding, literature review, and editing suggestions. All AI-generated code was reviewed and validated for accuracy. All authors take responsibility for the final manuscript’s accuracy and conclusions.

