## Supplemental Material for "Human germline mutation hotspots span multiple genomic scales and highlight a prominent role of maternal mutagenesis"


#### TABLE OF CONTENTS



| | |
|---|---|
| **Supplemental Methods and Materials:** | **2** |
| 1.1. Assessing population differences in mutation landscapes while accounting for sample size | 2 |
| 1.2. De novo mutation processing and confirmatory analysis | 2 |
| **Supplemental Figures:** | **4** |
| Supplemental Figure S1: Genomic Coverage and Mutation Enrichment within Hotspots. | 4 |
| Supplemental Figure S2: Distribution of Nfe Hotspots across the genome. | 6 |
| Supplemental Figure S3: Number of Nfe, Afr, and downsampled Nfe Hotspots. | 7 |
| Supplemental Figure S4: Hotspot Fraction Overlap with High Diversity Regions. | 7 |
| Supplemental Figure S5: Overlap Between Mutation Type Hotspot Intervals. | 8 |
| Supplemental Figure S6: Relationship Between Nfe and Afr Variant Density Enrichment Within Hotspots. | 8 |
| Supplemental Figure S7: GC content and CpG O/E Hotspot Mean Values. | 9 |
| Supplemental Figure S8: Maternal to Paternal Enrichment Ratios. | 9 |
| Supplemental Figure S9: Maternal and paternal DNM enrichment in hotspots at matched sample sizes. | 10 |
| Supplemental Figure S10. Spatial clustering of maternal and paternal DNMs. | 10 |
| Supplemental Figure S11: Fraction of hotspot coverage overlapping C>G enriched (CGER) regions. | 11 |
| Supplemental Figure S12: Maternal and paternal DNM and NCO enrichment in hotspots outside C>G-enriched (CGER) regions. | 12 |
| Supplemental Figure S13: Maternal and downsampled paternal DNM enrichment in hotspots outside C>G-enriched (CGER) regions. | 12 |
| Supplemental Figure S14: Maternal and paternal NCO enrichment in hotspots. | 12 |
| Supplemental Figure S15: Relationship between mutation type variants per 1 kb window and inferred hotspot wavelet scales. | 13 |
| Supplemental Figure S16: Variant counts and mutation spectra in African, European and downsampled European datasets. | 14 |
| Supplemental Figure S17: Genome-wide de novo mutation counts and densities by mutation class. | 15 |
| Supplemental Figure S18: Visual confirmation of local mutation density enrichment at chromosome 8p. | 15 |
| **Supplemental Tables:** | **16** |
| Supplemental Table S1: Online sources of genomic features, annotations, or other supporting data | 16 |
| Supplemental Table S2: gnomAD variant counts across filtering criteria | 16 |

### Supplemental Methods and Materials:

#### 1.1. Assessing population differences in mutation landscapes while accounting for sample size

Because differences in sample size can influence the number of segregating variants and, consequently, the power to detect mutation hotspots, we used hypergeometric projection to downsample Nfe variants to a sample size comparable to that of Afr. This approach accounts for the probability that a variant observed in the larger Nfe sample would remain segregating in a smaller sample, while preserving the allele frequency distribution expected under random subsampling.

For each Nfe variant, we calculated the probability of observing at least one copy of the alternate allele in a projected sample of Afr (n = 20,744). Using the Nfe allele count ($AC_{Nfe}$), Nfe allele number ($AN_{Nfe}$), and projected sample size ($AN_{Afr}$ = 41,488), we calculated the probability of retaining a variant as:

$P(X>0) = 1 - P(X=0)$, where

$$P(X = 0) = \frac{(AN_{\text{NFE}} - AC_{\text{NFE}})!}{AN_{\text{Afr}}! - ((AN_{\text{NFE}} - AC_{\text{NFE}}) - AN_{\text{Afr}})!}$$

If $AN_{Nfe}$ - $AC_{Nfe}$ was less than $AN_{Afr}$, then we defined $P(X>0)$ as 1 without performing this calculation, because, at those sites, every subsample of the size $AN_{Afr}$ must contain at least one copy of the alternate allele. Otherwise, we performed the calculation described above for each Nfe variant to estimate $P(X = 0)$ and $P(X>0)$ (by performing the calculations in log space for numerical stability). We then performed Binomial sampling for each Nfe variant using $P(X>0)$ as the probability of retention. Variants were retained when the sampling outcome was successful, generating a projected Nfe dataset with a sample size comparable to Afr.

We find that hypergeometric projection reduces the total number of Nfe variants from 106,551,060 to 79,803,615, which is ~8.7% (7,592,947) less than the number observed in Afr (Supplemental Table S2). Across accessible 1 kb windows, the Nfe projected dataset had fewer variants than Afr variants, as expected from lower population size in Europeans compared to Africans (Supplemental Fig. S16A). However, applying hypergeometric projection to Nfe variants did not qualitatively alter the mutation spectrum relative to either the Afr or the total Nfe variants (Supplemental Fig. S16B). Together, these analyses aim to control for the impact of sample size differences by downsampling Nfe variants. This approach effectively samples Nfe variants to numbers less than or comparable to Afr variants without biasing genome-wide patterns of mutations.

#### 1.2. De novo mutation processing and confirmatory analysis

De novo mutation data (n = 618,192) from 5,420 sequenced parent-child trios were retrieved from Palsson et al. 2025. DNMs were assigned to the same non-overlapping 1 kb windows used in our analyses of Nfe variants and classified into the seven mutation types described above. For each mutation type, DNM density was calculated by dividing the number of observed DNMs by the corresponding number of accessible mutation opportunities.

We first compared the genome-wide mutation spectra inferred from DNMs and Nfe variants and found broadly similar relative frequencies across mutation types (Supplemental Fig. S16 and S17A). We next assessed the genome-wide mutation densities across mutation types (Supplemental Fig. S17B). Consistent with previous studies, CpG C>T mutations exhibited the highest mutation density per genome-wide CpG site: approximately 17-fold higher than non-CpG C>T DNMs. As a positive control, we verified that the maternal C>G DNM density was elevated within the previously highlighted hotspot region on the first 20 Mb of chromosome 8p, averaging approximately 7-fold higher than the genome-wide mean (Supplemental Fig. S18).

### Supplemental Figures:

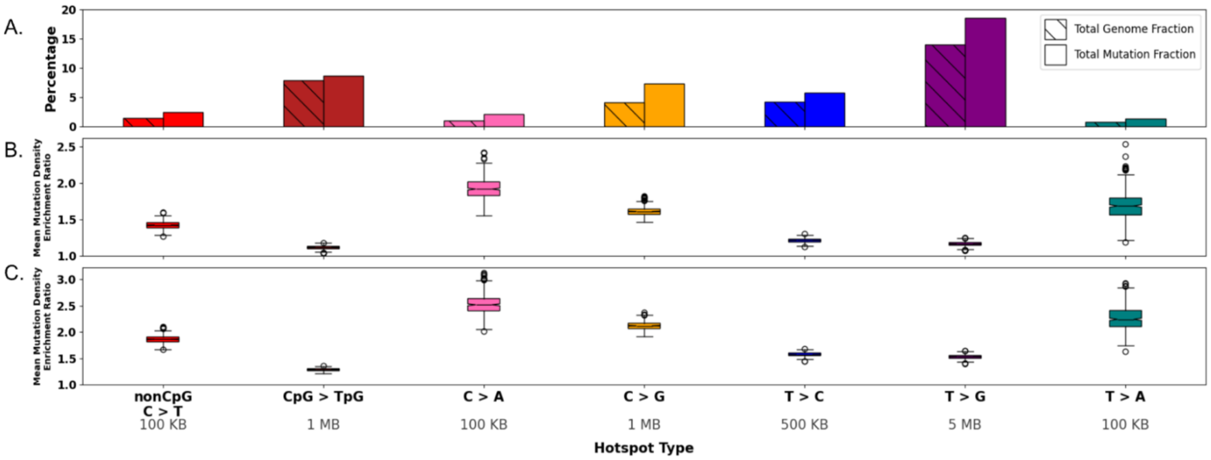


**Supplemental Figure S1: Genomic Coverage and Mutation Enrichment within Hotspots.**
(A) Fraction of total genome coverage and total de novo mutation counts from analyzed dataset within hotspots of different mutation types. (B) Bootstrapped mean DNM density enrichment above randomly sampled 1 kb windows outside hotspot intervals. (C) Bootstrapped mean DNM density enrichment above randomly sampled 1 kb windows outside hotspot intervals and with GC content 1.96 standard deviations of hotspot windows’ means.

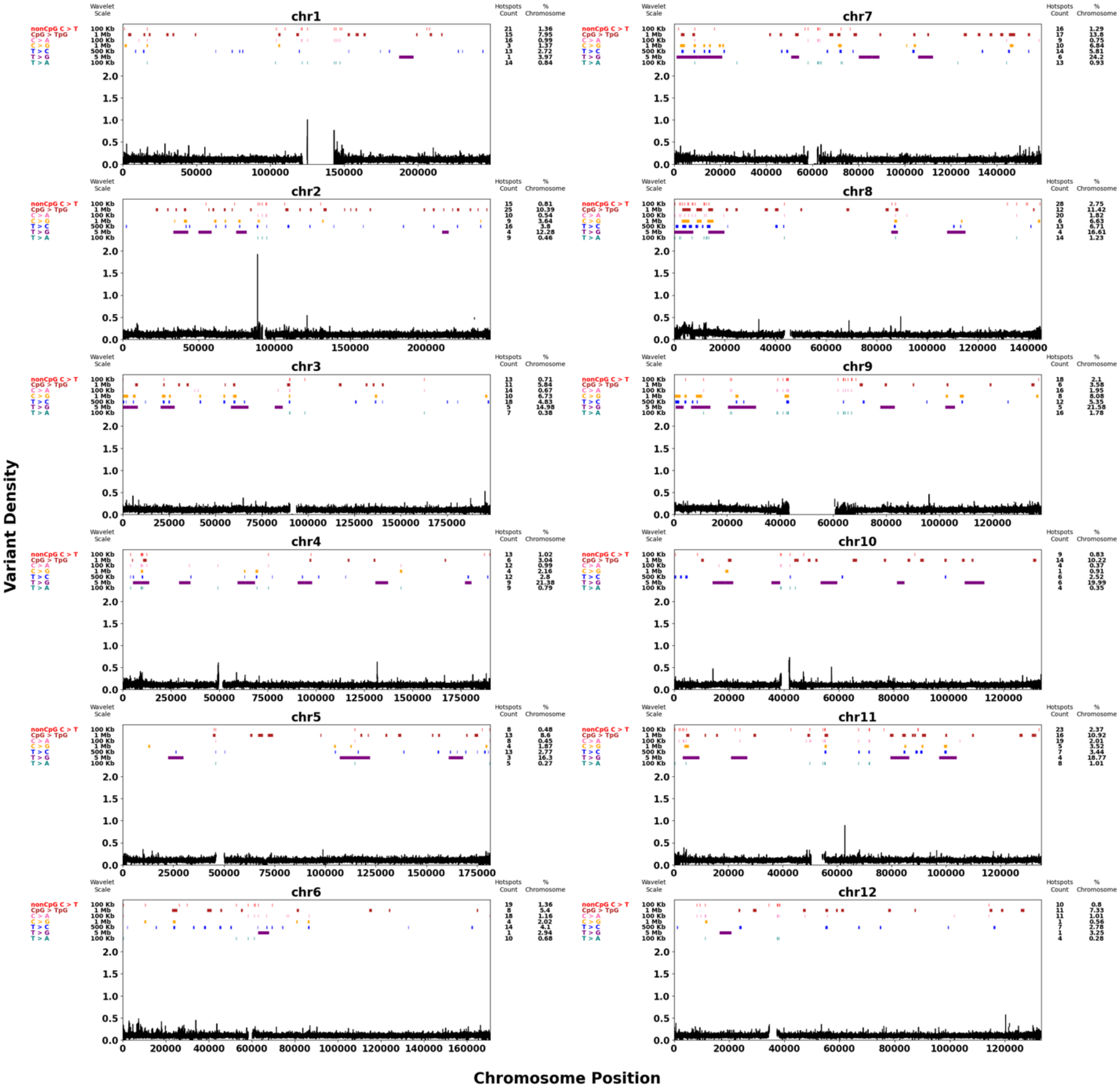

Variant Density

chr1
Wavelet Scale | Hotspots Count | % Chromosome
nonCpG C > T 100 Kb 21 1.36
CpG > TpG 1 Mb 15 7.95
C > A 100 Kb 16 0.99
C > G 1 Mb 3 1.37
T > C 500 Kb 13 2.72
T > G 5 Mb 1 3.97
T > A 100 Kb 14 0.84
2.0 1.5 1.0 0.5 0.0
0 50000 100000 150000 200000

chr2
Wavelet Scale | Hotspots Count | % Chromosome
nonCpG C > T 100 Kb 15 0.81
CpG > TpG 1 Mb 25 10.39
C > A 100 Kb 10 0.54
C > G 1 Mb 9 3.64
T > C 500 Kb 16 3.8
T > G 5 Mb 4 12.28
T > A 100 Kb 9 0.46
2.0 1.5 1.0 0.5 0.0
0 50000 100000 150000 200000

chr3
Wavelet Scale | Hotspots Count | % Chromosome
nonCpG C > T 100 Kb 13 0.71
CpG > TpG 1 Mb 11 5.84
C > A 100 Kb 14 0.67
C > G 1 Mb 10 6.73
T > C 500 Kb 18 4.83
T > G 5 Mb 5 14.98
T > A 100 Kb 7 0.38
2.0 1.5 1.0 0.5 0.0
0 25000 50000 75000 100000 125000 150000 175000

chr4
Wavelet Scale | Hotspots Count | % Chromosome
nonCpG C > T 100 Kb 13 1.02
CpG > TpG 1 Mb 6 3.04
C > A 100 Kb 12 0.99
C > G 1 Mb 4 2.16
T > C 500 Kb 12 2.8
T > G 5 Mb 9 21.38
T > A 100 Kb 9 0.79
2.0 1.5 1.0 0.5 0.0
0 25000 50000 75000 100000 125000 150000 175000

chr5
Wavelet Scale | Hotspots Count | % Chromosome
nonCpG C > T 100 Kb 8 0.48
CpG > TpG 1 Mb 13 8.6
C > A 100 Kb 8 0.45
C > G 1 Mb 4 1.87
T > C 500 Kb 13 2.77
T > G 5 Mb 3 16.3
T > A 100 Kb 5 0.27
2.0 1.5 1.0 0.5 0.0
0 25000 50000 75000 100000 125000 150000 175000

chr6
Wavelet Scale | Hotspots Count | % Chromosome
nonCpG C > T 100 Kb 19 1.36
CpG > TpG 1 Mb 8 5.4
C > A 100 Kb 18 1.16
C > G 1 Mb 4 2.02
T > C 500 Kb 14 4.1
T > G 5 Mb 1 2.94
T > A 100 Kb 10 0.68
2.0 1.5 1.0 0.5 0.0
0 20000 40000 60000 80000 100000 120000 140000 160000

chr7
Wavelet Scale | Hotspots Count | % Chromosome
nonCpG C > T 100 Kb 16 1.29
CpG > TpG 1 Mb 17 13.8
C > A 100 Kb 9 0.75
C > G 1 Mb 10 6.84
T > C 500 Kb 14 5.81
T > G 5 Mb 6 24.2
T > A 100 Kb 13 0.93
2.0 1.5 1.0 0.5 0.0
0 20000 40000 60000 80000 100000 120000 140000

chr8
Wavelet Scale | Hotspots Count | % Chromosome
nonCpG C > T 100 Kb 28 2.75
CpG > TpG 1 Mb 12 11.42
C > A 100 Kb 20 1.82
C > G 1 Mb 6 6.63
T > C 500 Kb 13 6.71
T > G 5 Mb 4 16.61
T > A 100 Kb 14 1.23
2.0 1.5 1.0 0.5 0.0
0 20000 40000 60000 80000 100000 120000 140000

chr9
Wavelet Scale | Hotspots Count | % Chromosome
nonCpG C > T 100 Kb 18 2.1
CpG > TpG 1 Mb 6 3.58
C > A 100 Kb 16 1.95
C > G 1 Mb 8 8.08
T > C 500 Kb 12 5.35
T > G 5 Mb 5 21.58
T > A 100 Kb 16 1.78
2.0 1.5 1.0 0.5 0.0
0 20000 40000 60000 80000 100000 120000

chr10
Wavelet Scale | Hotspots Count | % Chromosome
nonCpG C > T 100 Kb 9 0.83
CpG > TpG 1 Mb 14 10.22
C > A 100 Kb 4 0.37
C > G 1 Mb 1 0.91
T > C 500 Kb 6 2.52
T > G 5 Mb 6 19.99
T > A 100 Kb 4 0.35
2.0 1.5 1.0 0.5 0.0
0 20000 40000 60000 80000 100000 120000

chr11
Wavelet Scale | Hotspots Count | % Chromosome
nonCpG C > T 100 Kb 23 2.37
CpG > TpG 1 Mb 16 10.92
C > A 100 Kb 19 2.01
C > G 1 Mb 5 3.52
T > C 500 Kb 7 3.44
T > G 5 Mb 4 18.77
T > A 100 Kb 8 1.01
2.0 1.5 1.0 0.5 0.0
0 20000 40000 60000 80000 100000 120000

chr12
Wavelet Scale | Hotspots Count | % Chromosome
nonCpG C > T 100 Kb 10 0.8
CpG > TpG 1 Mb 11 7.33
C > A 100 Kb 11 1.01
C > G 1 Mb 1 0.56
T > C 500 Kb 7 2.78
T > G 5 Mb 1 3.25
T > A 100 Kb 4 0.28
2.0 1.5 1.0 0.5 0.0
0 20000 40000 60000 80000 100000 120000

Chromosome Position

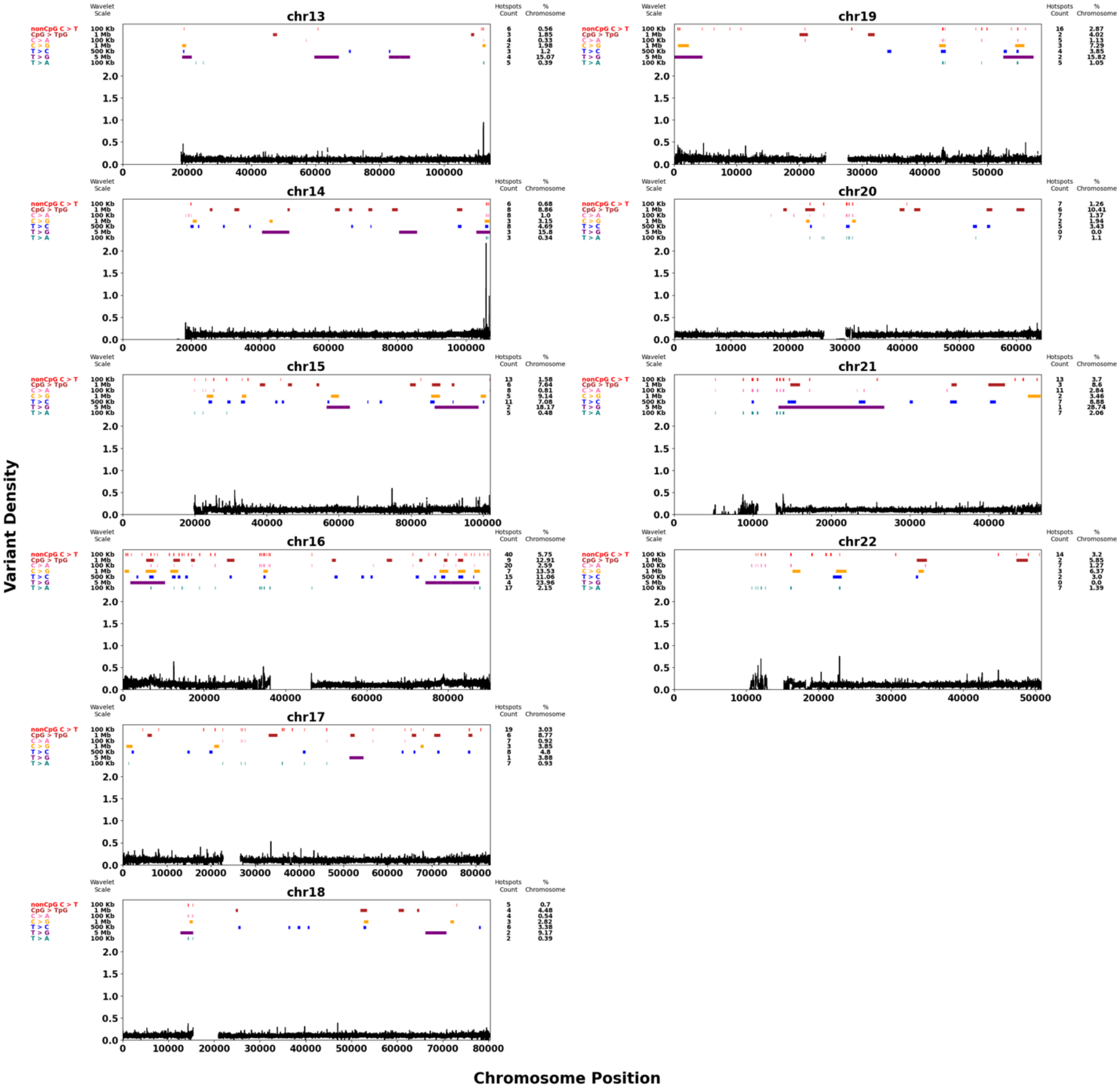


**Supplemental Figure S2: Distribution of Nfe Hotspots across the genome.**
Position distribution of mutation type hotspots by mutation type and the combined mutation density on all chromosomes. The black lines indicate the total mutation density across 1 kb windows. Upper color-coded lines indicate hotspot intervals of corresponding mutation types.

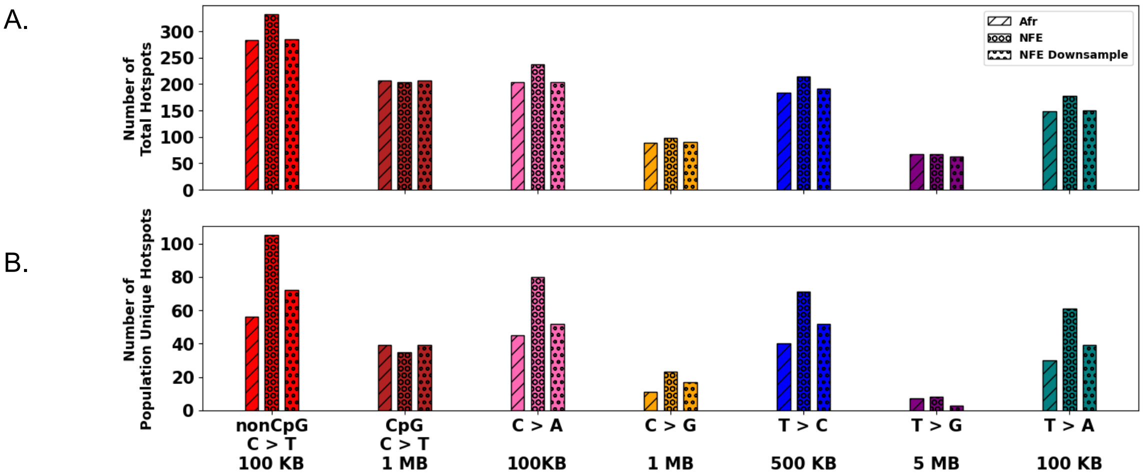


**Supplemental Figure S3: Number of Nfe, Afr, and downsampled Nfe Hotspots.**
(A) Total number of hotspots detected using African, non-Finnish European, and non-Finnish European downsampled variants. (B) Continental population unique hotspots using African, non-Finnish European, and non-Finnish European downsampled variants. Unique hotspots are defined as those with intervals not overlapping with hotspots intervals from the other population.

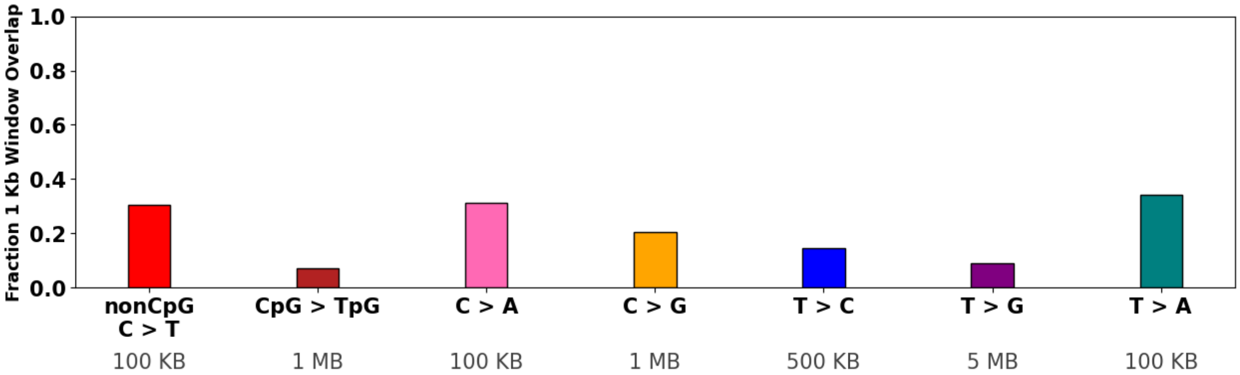


**Supplemental Figure S4: Hotspot Fraction Overlap with High Diversity Regions.**
Fraction of 1 kb windows from combined hotspot intervals overlapping high diversity 1 kb windows (with top 5% of combined mutation density values).

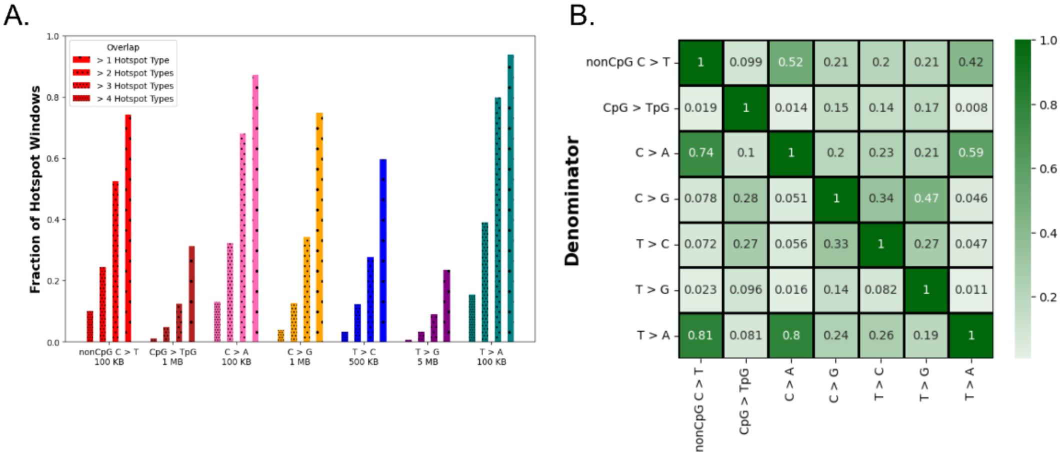


**Supplemental Figure S5: Overlap Between Mutation Type Hotspot Intervals.**
(A) Fraction of 1 kb hotspot windows overlapping other hotspot type windows for each set of hotspots. (B) Fraction of 1 kb windows overlapping specific mutation type’s hotspots windows for every mutation type. The rows indicate the mutation type window counts used as the denominator in the fraction calculation.

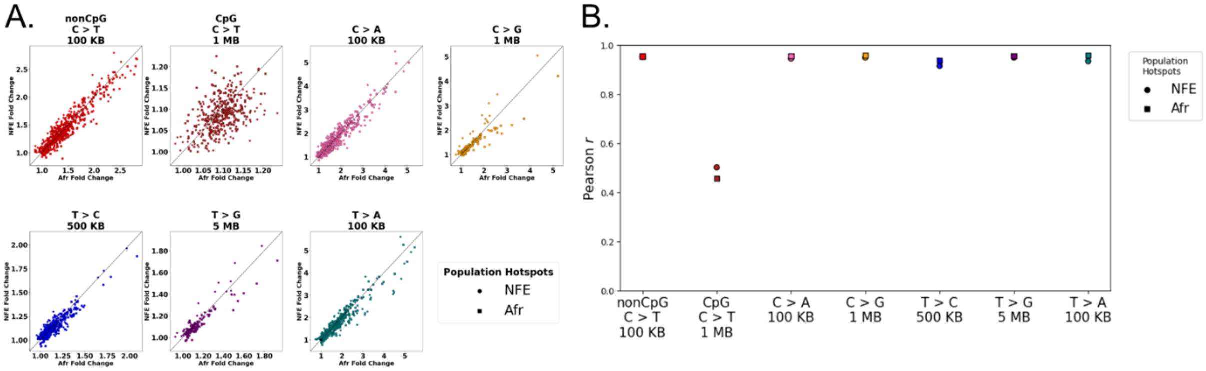


**Supplemental Figure S6: Relationship Between Nfe and Afr Variant Density Enrichment Within Hotspots.**
(A) Afr and Nfe variant density fold changes above correspond genome-wide means within each hotspot detected using Afr and Nfe variants. Circles indicate individual Nfe hotspots and squares indicate individual Afr hotspots (B) Pearson correlation values between Nfe and Afr hotspots’ FC relative to genome-wide mean across mutation types. Squares indicate correlations within hotspots detected using Nfe variants and circles indicate correlations within hotspots detected using Afr variants.

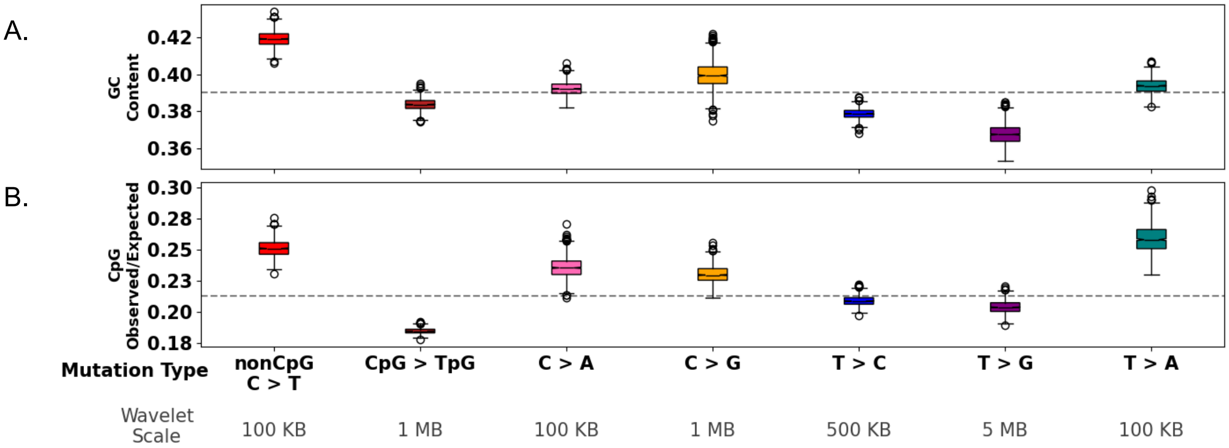


**Supplemental Figure S7: GC content and CpG O/E Hotspot Mean Values.**
Bootstrapped mean values within hotspots for (A) GC content and (B) CpG observed over expected ratios based on CpG site counts and expectations from GC content. Genome-wide mean values are shown with dashed lines.

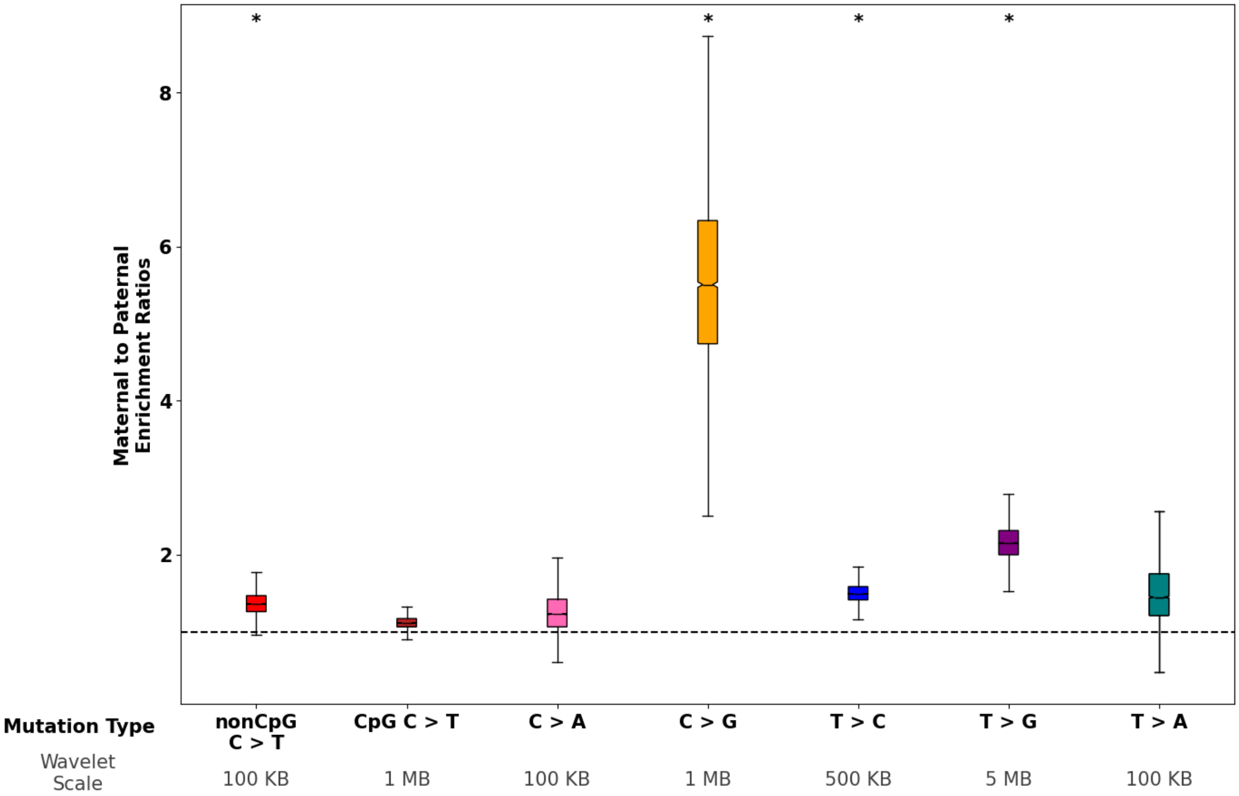


**Supplemental Figure S8: Maternal to Paternal Enrichment Ratios.**
Ratios between bootstrapped maternal and paternal DNM enrichment ratios above genome-wide null regions. Black asterisks indicate significant maternal DNM ratios based on having 0.05

quantile values above 1, after correcting for multiple hypothesis testing. Outlier fliers are not shown.

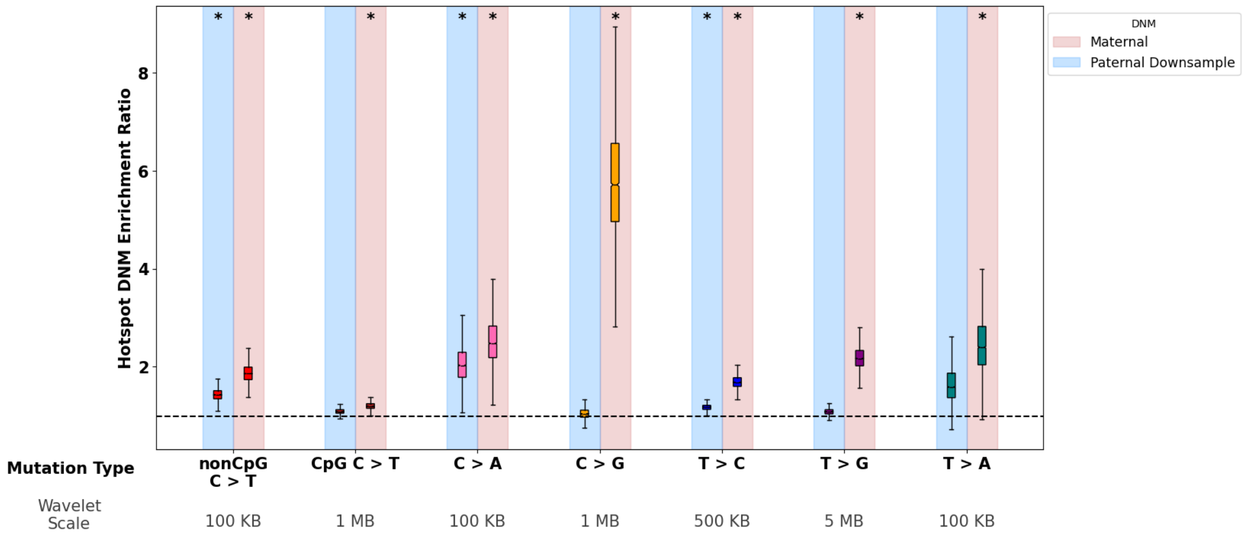


**Supplemental Figure S9: Maternal and paternal DNM enrichment in hotspots at matched sample sizes.**
As in Fig. 4, we compared maternal and paternal DNM enrichment ratios, after downsampling paternal DNMs to the same size as maternal DNMs. Outlier fliers are not shown.

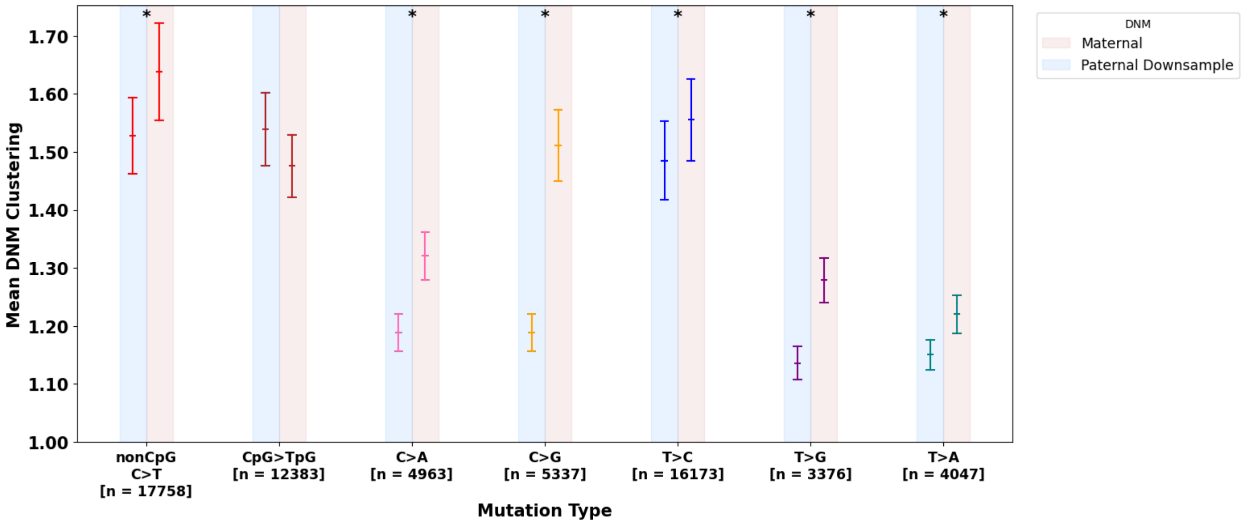


**Supplemental Figure S10. Spatial clustering of maternal and paternal DNMs.**

Coefficient of variation (CV) of inter-DNM distances for maternal and paternal DNMs in each mutation class, estimated by jackknife resampling across chromosomes; paternal DNMs were subsampled to match maternal counts. Error bars show 95% confidence intervals of the maternal-to-paternal CV ratio distributions. Asterisks indicate significance ($p \leq 0.05$ after correction for multiple testing) based on matched jackknife maternal-to-paternal CV ratios.

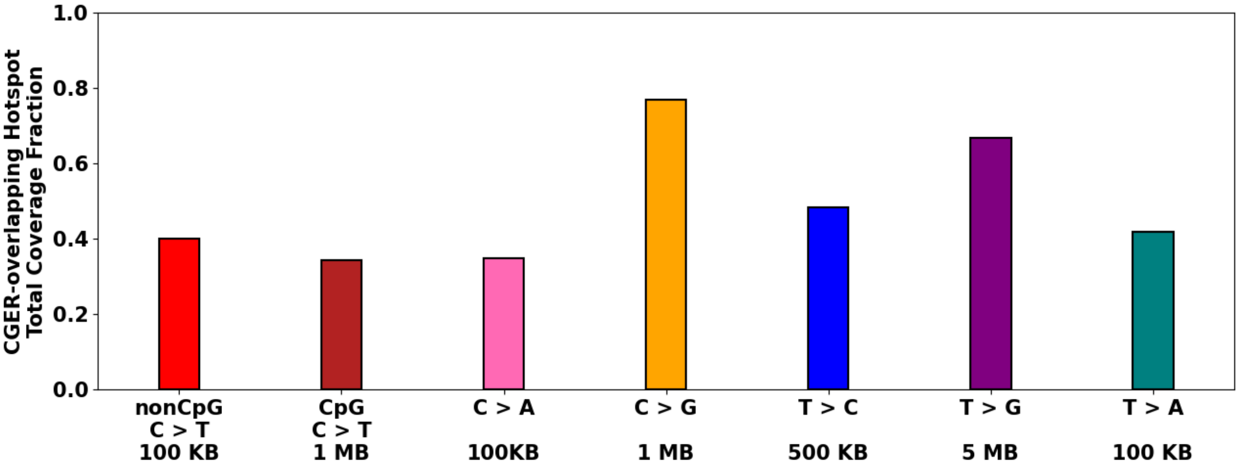


**Supplemental Figure S11: Fraction of hotspot coverage overlapping C>G enriched (CGER) regions.**

Fraction of total hotspot coverage contributed by hotspots overlapping CGERs. Overlap with 1 Mb CGERs from Jónsson et al. 2017 was determined for all hotspots. The fraction coverage of these hotspots compared to all hotspots of each mutation type is shown.

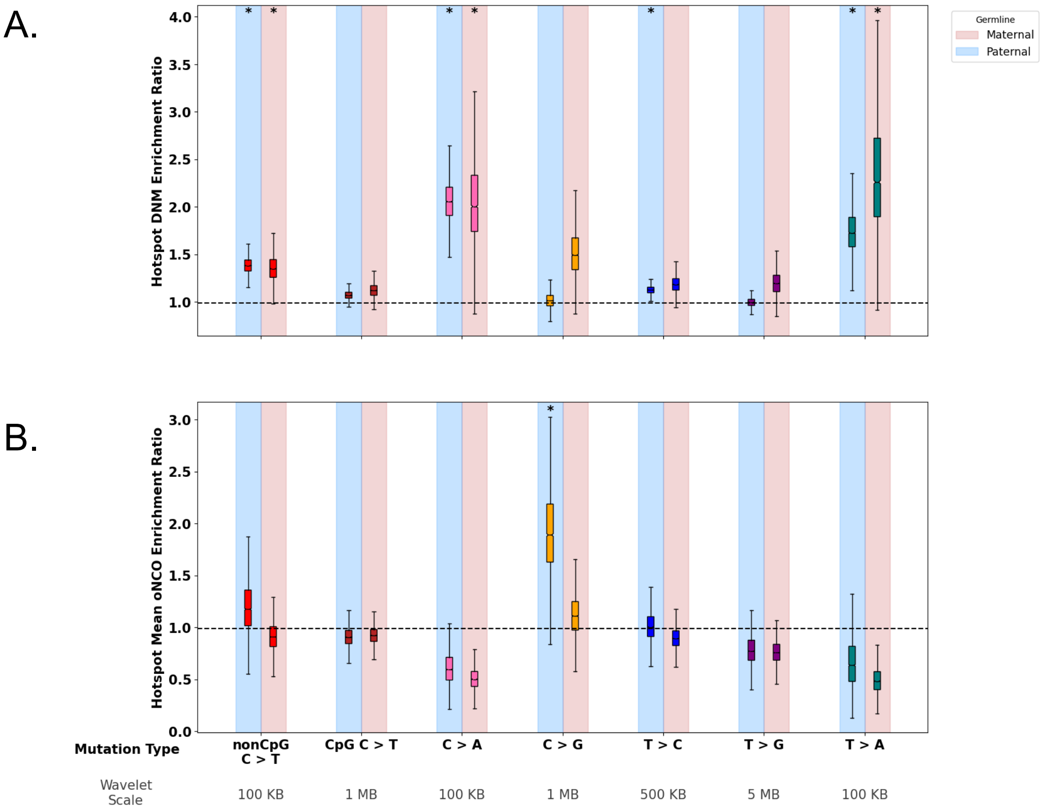

**Supplemental Figure S12: Maternal and paternal DNM and NCO enrichment in hotspots outside C>G-enriched (CGER) regions.**
As shown in Fig. 4 with comparisons between maternal and paternal DNM enrichment ratios (A) and oNCOs (B) within hotspots that do not overlap with C>G enriched regions. Outlier fliers are not shown.

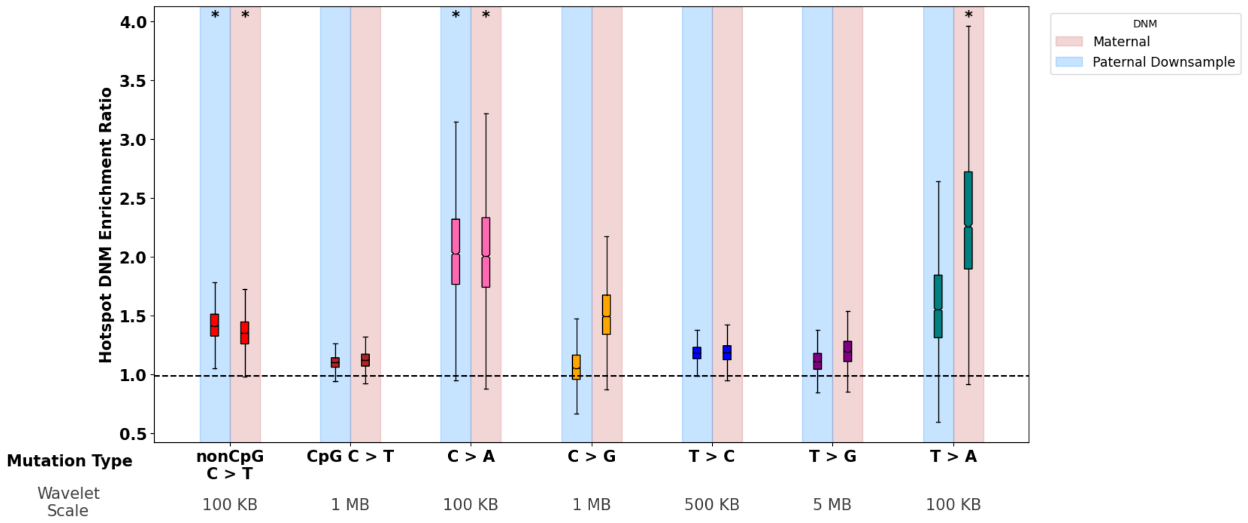


**Supplemental Figure S13: Maternal and downsampled paternal DNM enrichment in hotspots outside C>G-enriched (CGER) regions.**
As shown in Fig. 4 with comparisons between maternal and downsampled paternal DNM enrichment ratios. Outlier fliers are not shown.

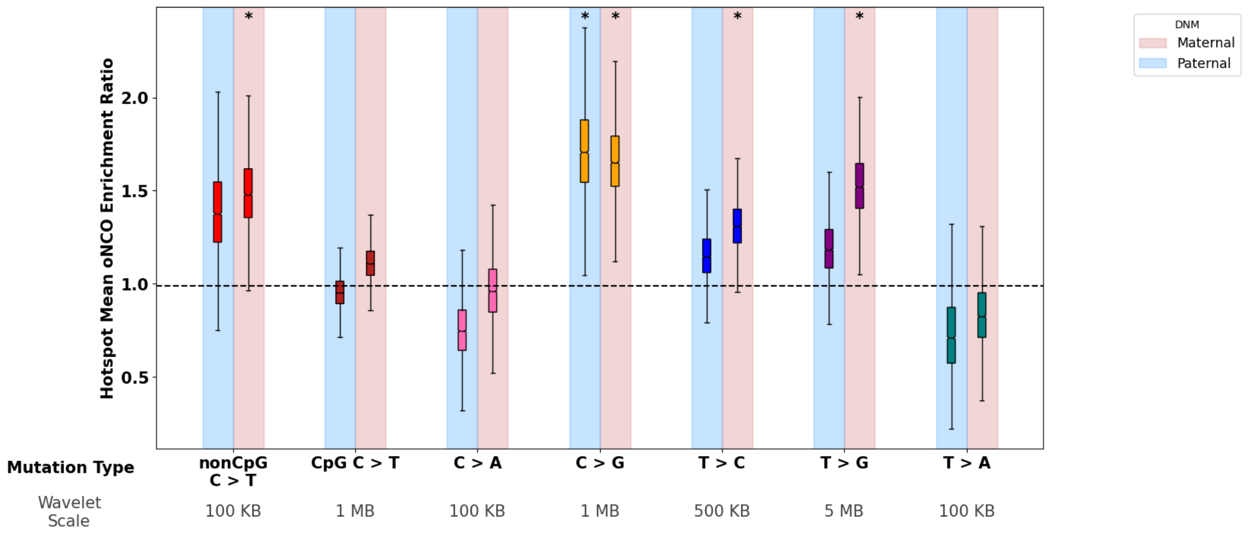


**Supplemental Figure S14: Maternal and paternal NCO enrichment in hotspots.**
As in Fig. 4 portraying mean maternal and paternal oNCO density values within resampled hotspots compared to randomly sampled genomic regions. Outlier fliers are not shown.

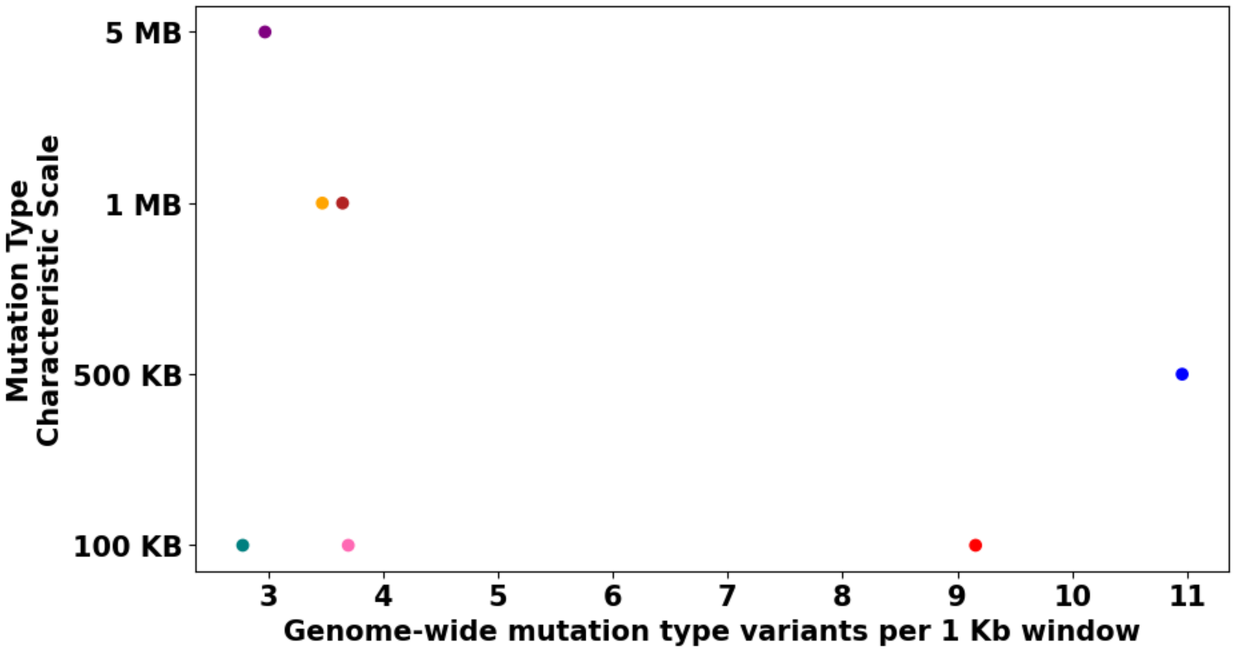


**Supplemental Figure S15: Relationship between mutation type variants per 1 kb window and inferred hotspot wavelet scales.**
Across the 7 mutation types, the x axis shows total mutation type variants divided by the total analyzed 1 kb windows across the genome while the y axis shows the characteristic wavelet scale used for hotspot detection.

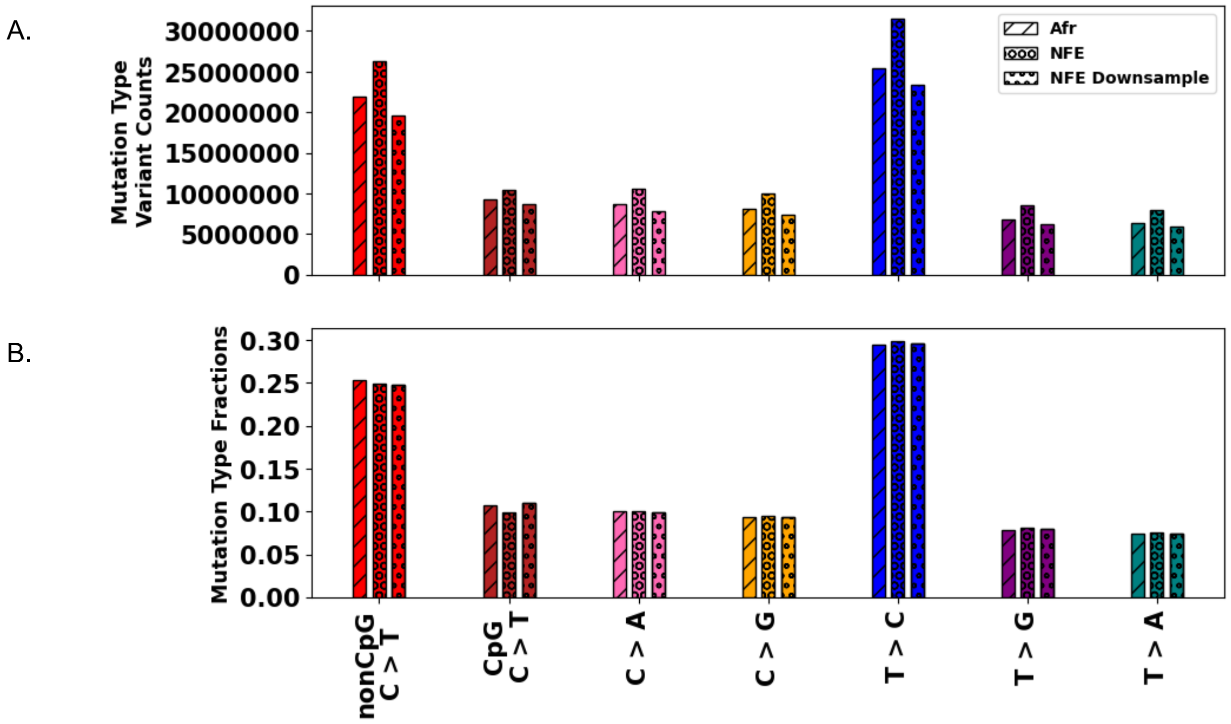

**Supplemental Figure S16: Variant counts and mutation spectra in African, European and downsampled European datasets.**
(A) Total mutation counts using Afr, Nfe, and Nfe downsampled variants within analyzed 1 kb windows. (B) Fraction of mutations within total numbers of Afr, Nfe, and downsampled Nfe within analyzed 1 kb windows.

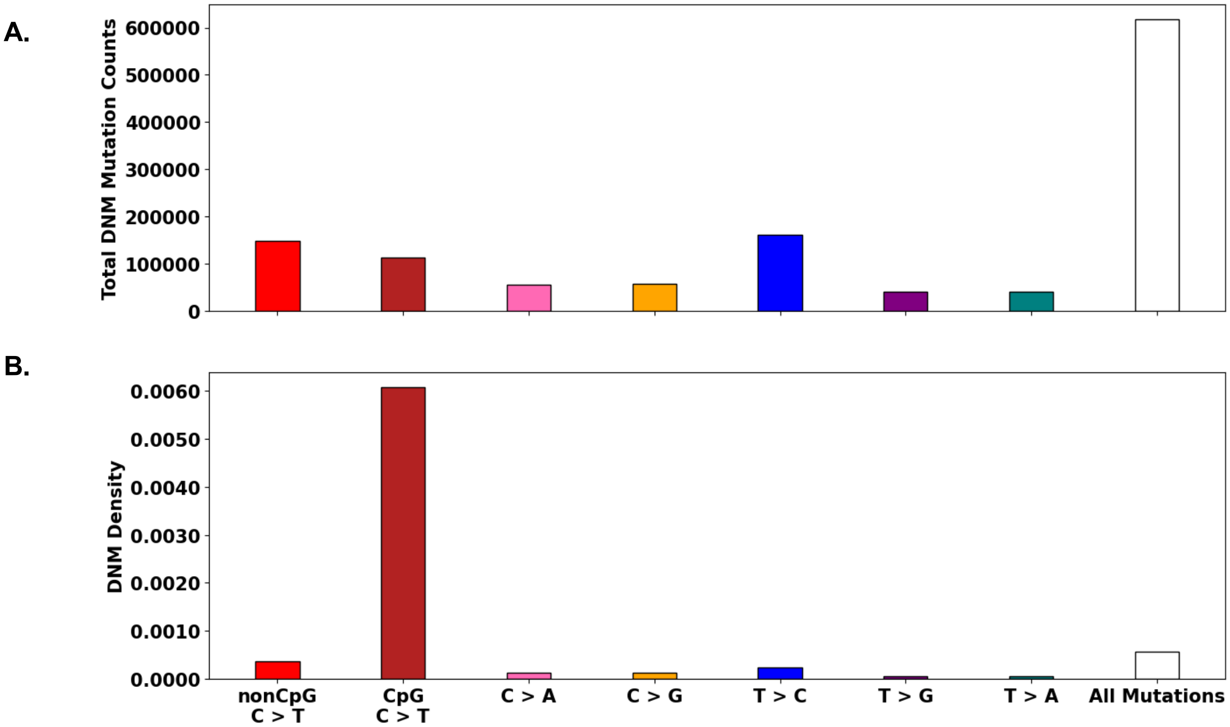



**Supplemental Figure S17: Genome-wide de novo mutation counts and densities by mutation class.**
(A) Total DNM counts by mutation type within all 1 kb tiled windows across hg38. (B) Total DNM counts normalized by total mutation opportunity within all 1 kb tiled windows across hg38.

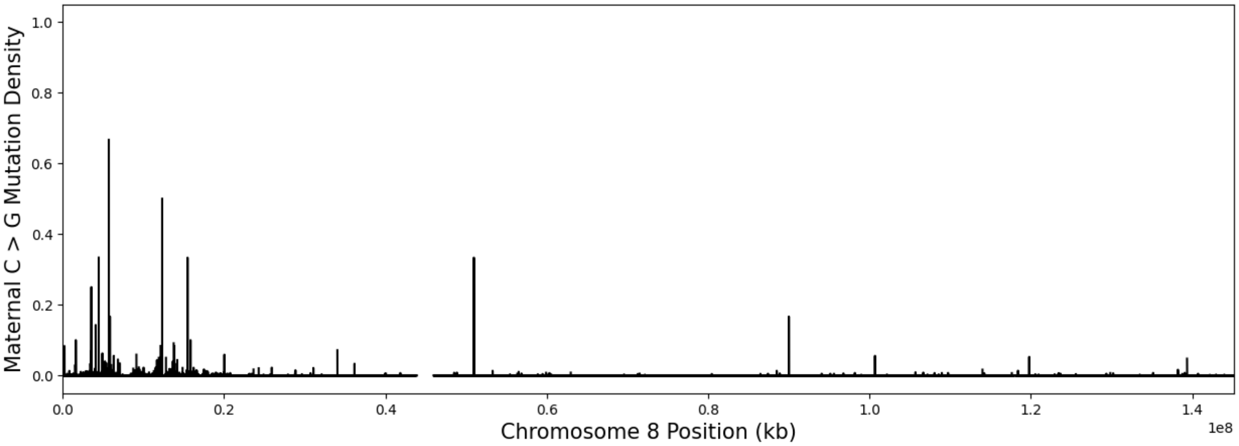

**Supplemental Figure S18: Visual confirmation of local mutation density enrichment at chromosome 8p.**
Maternal C>G DNM density values in 1 kb windows tiling chromosome 8.

#### Supplemental Tables:

**Supplemental Table S1: Online sources of genomic features, annotations, or other supporting data**

| Genomic Features, Annotations, or Other Supporting Data | Publication | Download Link |
| --- | --- | --- |
| gnomAD v. 3.1.2 | https://pubmed.ncbi.nlm.nih.gov/38057664/ | https://gnomad.broadinstitute.org/data#v3 |
| 241-way mammal alignment phyloP scores | https://pubmed.ncbi.nlm.nih.gov/37104599/ | https://hgdownload.soe.ucsc.edu/goldenpath/hg38/cactus241way/cactus241way.phyloP.bw |
| Gene annotations for exon masking | https://pubmed.ncbi.nlm.nih.gov/39565199/ | https://hgdownload.gi.ucsc.edu/goldenPath/hg38/bigZips/genes/hg38.knownGene.gtf.gz |
| Pedigree sequencing DNM data | https://pubmed.ncbi.nlm.nih.gov/39843742/ | https://doi.org/10.5281/zenodo.14025564 |
| Bisulfite Seq Human Sperm (D1; 23 YO) CpG Methylation Fraction | https://pubmed.ncbi.nlm.nih.gov/37550724/ | https://www.ncbi.nlm.nih.gov/geo/download/?acc=GSM6921246&format=file&file=GSM6921246%5FD1a%2Emeth%2Egz |
| Repli-seq from K562 cell line | https://pubmed.ncbi.nlm.nih.gov/19966280/ | http://hgdownload.cse.ucsc.edu/goldenpath/hg19/encodeDCC/wgEncodeUwRepliSeq/wgEncodeUwRepliSeqK562WaveSignalRep1.bigWig |
| deCODE sex-averaged recombination map | https://pubmed.ncbi.nlm.nih.gov/30679340/ | https://www.science.org/doi/suppl/10.1126/science.aau1043/suppl_file/aau1043_datas3.gz |

**Supplemental Table S2: gnomAD variant counts across filtering criteria**

| Filtering Criteria | Number of gnomAD SNVs |
| --- | --- |

| | |
|---|---|
| PASS flag variants | 644,267,978 |
| Variants after putatively conserved, repeat, and exon filtering | 215,987,964 |
| Major allele-polarized filtered Nfe variants | 106,551,060 |
| Major allele-polarized filtered Nfe singleton variants | 61,376,478 |
| Major allele-polarized filtered Afr variants | 87,396,562 |
| Major allele-polarized filtered Afr singleton variants | 41,385,713 |
| Major allele-polarized filtered downsampled Nfe variants | 79,803,615 |
| Major allele-polarized filtered downsampled Nfe singleton variants | 37,490,723 |
